# Haplotype-based analyses reveal fine-scale population structure and candidate signatures of selection among ethnolinguistic groups in The Gambia

**DOI:** 10.64898/2026.12.13.773704

**Authors:** Mustapha Dibbasey, Kevin Esoh, Ndong Ignatius Cheng, Blessed Etoketim, Eniyou Oriero, Muminatou Jallow, Palwende Boua, Carla Cerami, Umberto D’Alessandro, Prachard Issarapu, Matt J Silver, Lucas Amenga-Etego, David J. Conway, Alfred Amambua-Ngwa

## Abstract

The Gambia has hosted some of the largest population-based studies of infectious disease in Africa, yet the fine-scale genetic structure and adaptive history of its ethnolinguistic groups remain poorly resolved. Here we analyse genome-wide genotypes from 4586 individuals representing seven ethnolinguistic groups in the Gambia. Despite extensive shared ancestry, we reveal fine-scale structure that broadly corresponds to self-identified ethnolinguistic identity, with the greatest differentiation between Fula and Jola, close co-ancestry between Wollof and Serere, and Mandinka showing the greatest local admixture. Self-identified Fula individuals were separated into two clusters; Fula-1 is the most differentiated of all groups. Genome-wide scans identify the MHC on chromosome 6 as a shared target of recent positive selection, enriched for antigen-processing and immune-regulatory genes. Scans for balancing selection signature highlight the MHC (HLA), the β-globin locus and several immune-regulatory loci. Ethnic-specific analyses reveal a Fula-sweep spanning LCT/MCM6/DARS locus, consistent with pastoralism-associated lactase persistence in Fulani population in Africa, and a Jola- and Mandinka-sweep around APOL family (APOL1-6) and RBFOX2 genes, consistent with coastal adaptation to infectious pressure. These findings reveal fine-scale population structure among geographically proximate populations, which should be considered in the design of future population-based association and intervention studies in West Africa. We also identified signatures consistent with recent positive and balancing selection.

## Introduction

The Gambia is a small West African nation with a long history of trans-Sahelian trade, migration, and cultural exchange^1,2^. Despite its limited geographic size, the country is home to multiple ethnolinguistic groups classified as Mandinka, Fula, Jola, Wollof, Serehule, Manjago and Serere, which though partially sympatric, are socially and culturally distinct and often practice endogamy, potentially contributing to genetic isolation within ethnicities. The population history of The Gambia has also been shaped by complex historical patterns of migration, including trans-Saharan trade routes, gene flow from neighbouring African countries, and more recent colonial demography, all of which potentially left distinct genetic signatures in modern Gambian genomes^2^. In African populations, population genetic structure has been shown to correlate with geography, ethnicity, and shared cultural practices, suggesting that such patterns may be particularly pronounced in a small, stratified country like The Gambia^3–8^. Understanding this structure is important not only for reconstructing demographic history but also for interpreting disease susceptibility, resolving adaptive evolution, and the genetic architecture of complex traits in West African populations.

The Gambia population has been the focus of many of the largest population-based studies of infectious diseases that inflict mortality and exert strong selection pressure on the human genome. Since the 1980s, health and demographic surveillance systems and landmark clinical trials such as the pneumococcal and *haemophilus influenzae* type b conjugate vaccine trials, and insecticide-treated bed nets efficacy trial have shaped global health policy^9–15^. The Gambia cohorts were also included in some of the first genome-wide association studies of severe malaria, tuberculosis and trachoma infection in Africa and contributed to the 1000 Genomes Project reference panel^1,16–20^. These large-scale genome-wide association studies have discerned a detectable population structure mirroring self-reported ethnolinguistic affiliation in The Gambia^2,16–19,21^ but its extent has not been characterised, and its potential effect on population-based studies, including the earlier GWAS, remains unknown. It is also unclear how this structure relates to signatures of selection within individual ethnolinguistic groups, and what processes shaped them.

Conventional population genomic analysis methods could allow for high-resolution characterization of both population structure at fine-scale level and genomic signatures of selection. Principal component analysis, ADMIXTURE clustering, allele-frequency-based and haplotype-based approaches such as FineSTRUCTURE can resolve subtle subpopulation differences and clarify ancestral relationships^22,23^. In parallel, genome-wide selection scans using statistics such as Wright’s fixation index (*F_ST_*), integrated haplotype score (iHS), cross-population extended haplotype homozygosity (XP-EHH), and beta-scan provide a powerful toolkit for detecting genomic signatures consistent with recent positive and balancing selection^4,8,24^.

It is possible that heterogeneous ecological and health exposures across The Gambia have produced both shared and population-specific signatures of natural selection. Differences in the historical burden, seasonality and spatial distribution of infections including malaria, tuberculosis and trypanosomiasis, alongside variation in diet and other environmental factors, may have shaped distinct adaptive trajectories among ethnic populations across coastal and inland ecological zones. Well documented genomic signatures of selection in African populations include the *HBB* locus, where heterozygote advantage at HbS alleles confers protection against severe malaria, and *G6PD*-deficiency alleles. These loci show evidence of balancing selection in African populations due to protection against severe malaria ^25–27^.

Nevertheless, there are limited comprehensive genome-wide scans for adaptive signatures/signatures of positive selection beyond balancing selection, particularly those contrasting ethnolinguistic groups within ethnically diverse but small geographic ranges like The Gambia. Identifying population-specific genomic loci under selection can reveal novel adaptive variants and provide insights into the interplay between genetic variation, environmental exposure, disease burden and pave strategies for future customised interventions and precision public health in The Gambia.

In this study, we analysed genome-wide SNP genotype data from 6,005 Gambian individuals surveyed across multiple ethnolinguistic groups recruited through the MalariaGEN project^16^ and Gambia Genome Variation Project^28^. Using complementary allele-frequency and haplotype-based population genetic approaches, we deconvolute population genetic structure, ancestry composition, and haplotype sharing patterns across Gambian ethnolinguistic groups. We further revealed signatures of recent positive and long-term balancing selection, identifying genomic loci probably shaped by infectious diseases and other environmental agents influencing diet and past life histories. Together, these analyses contribute to a comprehensive view of the adaptive landscape of Gambian populations and contribute to broader understanding of human genetic diversity and evolutionary dynamics.

## Results

A total of 5500 Gambians with illumina_omni2.5M genome-wide SNP genotypes generated by the MalariaGEN consortium^16,17^ and 505 individuals from Gambia Genome Variation Project_GRCh37^28^, representing the ethnic diversity of the country, were analysed (**Supplementary Figure 1**). From questionnaire-based self-identification, individuals were ethnically classified as Mandinka (n=1893) or Fula (n=1028), which constituted the largest groups in the dataset, followed by Wollof (n=878) and Jola (n=845), with otherethnolinguistic groups (Serehule; n=47, Serere; n=50, and Manjago; n=47) contributing only a small fraction (less than 5%, n=144) of participants^16,17^. Sample level quality controls (QC) were performed to remove samples with call rate below 95%, and those with extreme heterozygosity and inbreeding coefficient beyond the predefined QC threshold shown in the **Supplementary Figure 2**. Following QC steps, data from 202 individuals were excluded.

Additionally, samples without ethnolinguistic information (N=1217) were also excluded and unrelated 4586 individuals were finally analysed for population genetic structure and selection.

### Distinct ancestral composition and haplotype-sharing among the ethnolinguistic groups

Population structure analyses using standard principal-component analysis (PCA) with LD pruned SNPs and 114,333 ancestry informative markers (AIMs) mainly separated many of the Fula, Jola and Wollof individuals (Figure 1A, **Supplementary Figure 3**), while the Mandinkas overlapped with otherethnolinguistic groups. Overall, pairwise Hudson pairwise population differentiation determined by *F*_ST_ values ranged from 0.000 to 0.005, indicating a low level of genome-wide differentiation among the Gambian ethnolinguistic groups (Figure 1B). These results suggest substantial shared ancestry and gene flow among ethnolinguistic groups, who live in close geographic proximity across The Gambia. Detailed analysis and description of dimensionality-reduction and *F*_ST_ analyses are provided in the supplementary file (**Supplementary Note 1**).

**Figure 1.**
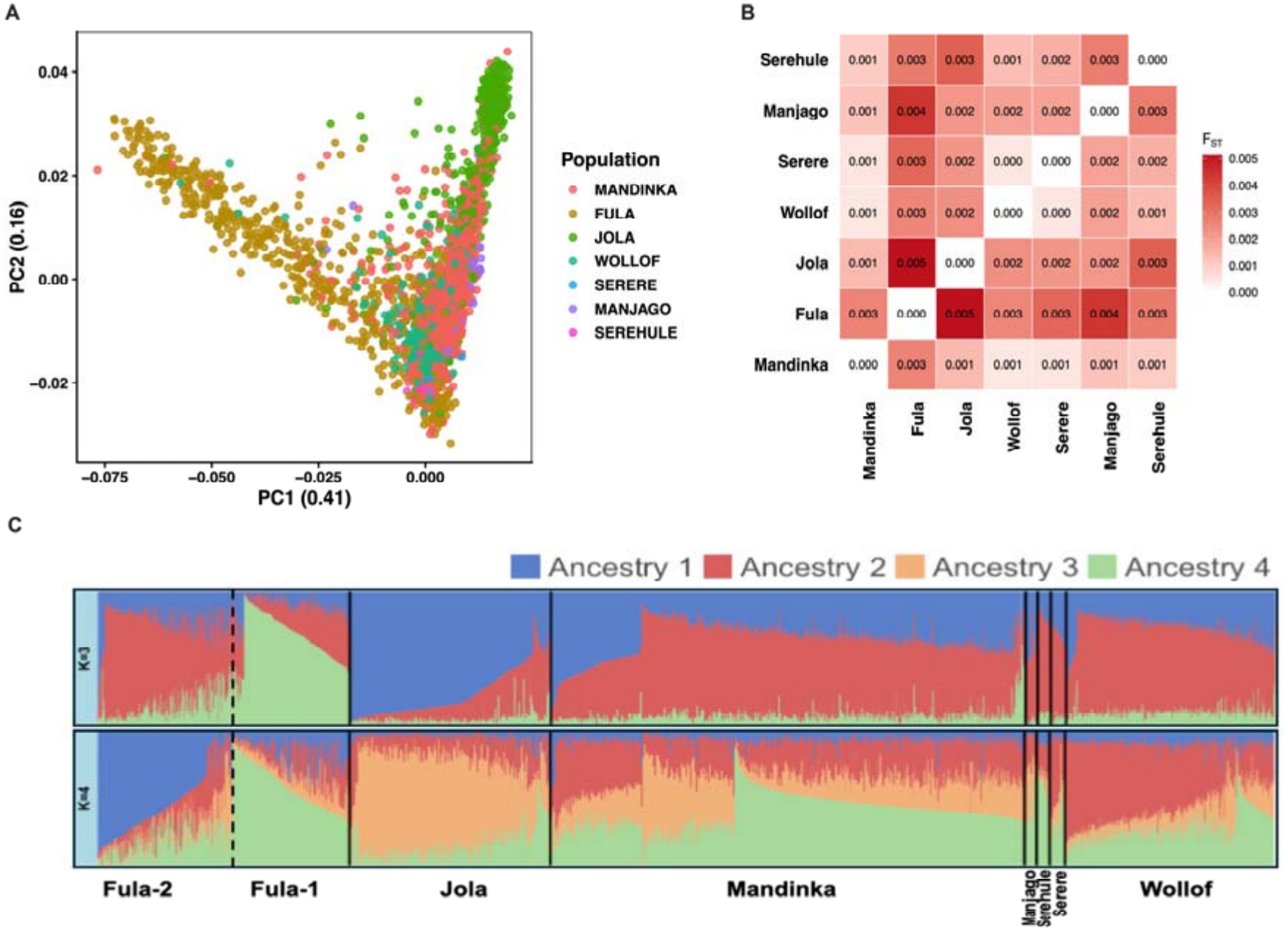
**Population genetic structure and admixture in human population in The Gambia**. A) Principal component analysis plot showing a central cluster and two divergent clusters of Fula and Jola, B) Pairwise population *F_ST,_* C) Individuals admixture proportions with one bar per individual for K=3 (row I) and K = 4 (row II) using ADMIXTURE 1.4.0 software. Surveyed ethnolinguistic groups are separated by vertical black lines and named at the bottom. The Fula-1 and Fula-2 separated by dotted line.

To characterise the local ancestral composition, we performed model-based ADMIXTURE^29^ analysis using 114,333 highly informative SNPs knowns as ancestry informative markers (AIMs), as previously described^30^. Cross-validation (CV) across multiple *K*-values indicated consistent ancestry patterns discernible by ethnicities. The highest genetic differentiations were captured by K=3 and K=4 as shown in the cross-validation analysis (**Supplementary Figure 4A**). At *K* = 3, three broad ancestral components were evident: ancestry 1 enriched in the Jola, ancestry 2 shared among the other populations including a subgroup of those identifying as Fula-2, while the third ancestry delineated a more homogeneous group (referred to here as Fula-1), with the least shared ancestry proportion **(Figure 1C)**. The co-ancestry similarity between Fula-2 and other ethnicities likely reflect admixture with other ethnicities, given the geographic and historical proximity ofethnolinguistic groups in The Gambia. At *K* = 4, the ancestral heterogeneity and higher admixture with other ethnicities by the Mandinka was more apparent (**Figure 1C**). Hudson *F_ST_* analysis showed the Fula-1 to be the most divergent, with pairwise *F_ST_* against other groups ranging from 0.012 to 0.017. The highest pairwise *F*_ST_ was Fula-1 against the Jola (*F_ST_* =0.017) (**Supplementary Figure 4C**. Sub-clustering within the Fula was evident following within-ethnicity PCA (Supplementary figure 5 **A-D**).

To further assess co-ancestry among populations, we analysed haplotype-based identity-by-descent (IBD) segments inferred using RefinedIBD, implemented in Beagle21. Comparisons of pairwise IBD sharing revealed variation in recent shared ancestry within and between Gambian ethnolinguistic groups. The IBD-sharing patterns revealed a distinct separation of Jola and some Fula individuals, corroborating the PCA results while providing finer resolution of recent shared ancestry and subclustering within the Wollof (**Figure 2A**).

**Figure 2.**
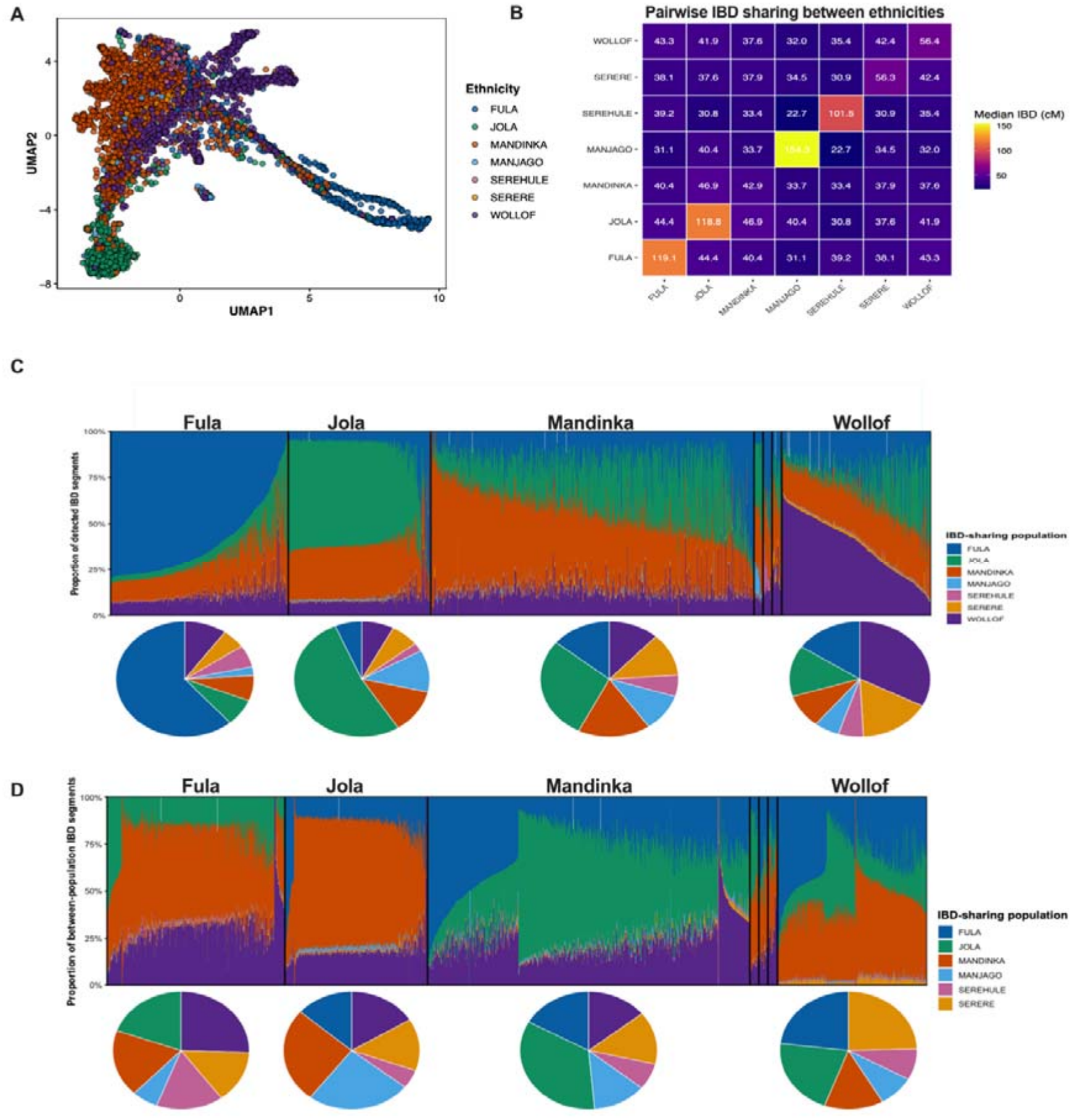
Within- and between-group IBD sharing and ancestral composition of Gambian ethnolinguistic groups. **A)** UMAP representation of individual-level IBD sharing patterns within and between ethnolinguistic groups using IBD segment length (cM). **B)** Median total length (cM) of IBD segments shared between individual pairs, comparing within- and between-group pairs. **C)** Number of refinedIBD segment lengths (cM) shared within and between ethnolinguistic groups and **D)** Number of refinedIBD segment lengths (cM) shared between ethnolinguistic groups only, illustrating differences in the extent of shared genomic segments across pairwise comparisons. The sample sizes for each ethnolinguistic groups used for refinedIBD analysis as well as the proportions for pie charts are stated in supplementary table 4.

Overall, median IBD segment lengths were greater among within-group than between-group pairs (**Figure 2B; Supplementary Figure 7A**). The highest within-group median IBD segment length sharing was amongst the Manjago, followed by the two Fula subgroups and Serehule potentially reflecting greater recent shared ancestry associated with endogamous and consanguineous practices which were consistent with high median EMIBD9 inbreeding coefficient (Figure 2B; Supplementary Table 1 and 2). The elevated within-Jola median IBD segment length reflects recent shared ancestry, but low EMIBD9^31^ inbreeding coefficient (F=0.0086) suggest this is due to endogamy, restricted effective population size, or population structure rather than widespread recent consanguinity practice. The least within-group median IBD segment length sharing in the Mandinka complemented by the least median EMIBD9 inbreeding coefficient (F=0.0079) further indicates limited recent endogamy practice or inbreeding within the Mandinka (**Figure 2B**; Supplementary Table 1,2,3). Another interesting pattern was that the Mandinka population shared a higher proportion of longer IBD segments (predominantly longer than 20cM) with Jola individuals as well as across both shorter and longer segment-length categories than with other Mandinka individuals (**Supplementary Figure 6**). This is consistent with relatively recent shared ancestry and potentially recent exogamy practice between the two ethnolinguistic groups.

To characterise the relative contribution of within- and between-group IBD segments length sharing at a finer scale, we generated admixture-like visualisations of IBD-sharing proportions for everyone, with and without members of own ethnicity. These analyses reinforced the predominance of within-group sharing, while also highlighting the magnitude of co-ancestry with other ethnolinguistic groups (**Figure 2C–D; Supplementary Figure 7, Supplementary Table 4**). When within-group pairs were masked, Mandinka-associated IBD segments sharing remained evident across the other ethnolinguistic groups, suggesting extensive sharing of recent ancestry between Mandinka and multiple groups.

### Fine-scale population structure among Gambia ethnolinguistic groups

To further resolve the genetic relationship between Gambian ethnolinguistic groups, we phased the genotype matrix and applied additional haplotype-based methods exploiting linkage disequilibrium (LD) pattern among SNPs from a random subset of samples representing each ethnolinguistic group. Because substantial within-group heterogeneity was observed from the random subset of samples (**Figure 3A)**, individuals were eventually selected according to their ADMIXTURE K=4 ancestry profiles to enrich the analysis for genetically more homogeneous representatives of each ethnolinguistic group^2^. The genetically homogeneous sample subset included 230 individuals comprising 50 Mandinka, 50 Fula (23 Fula-1, 27 Fula-2), 50 Jola, 50 Wollof, 10 Serehule, 10 Serere and 10 Manjago individuals. This resulting subset was subjected to the ChromoPainter tool, implemented within the FineSTRUCTURE library^22^, to perform hierarchical clustering on the resulting coancestry (copying) vectors from these populations.

**Figure 3:**
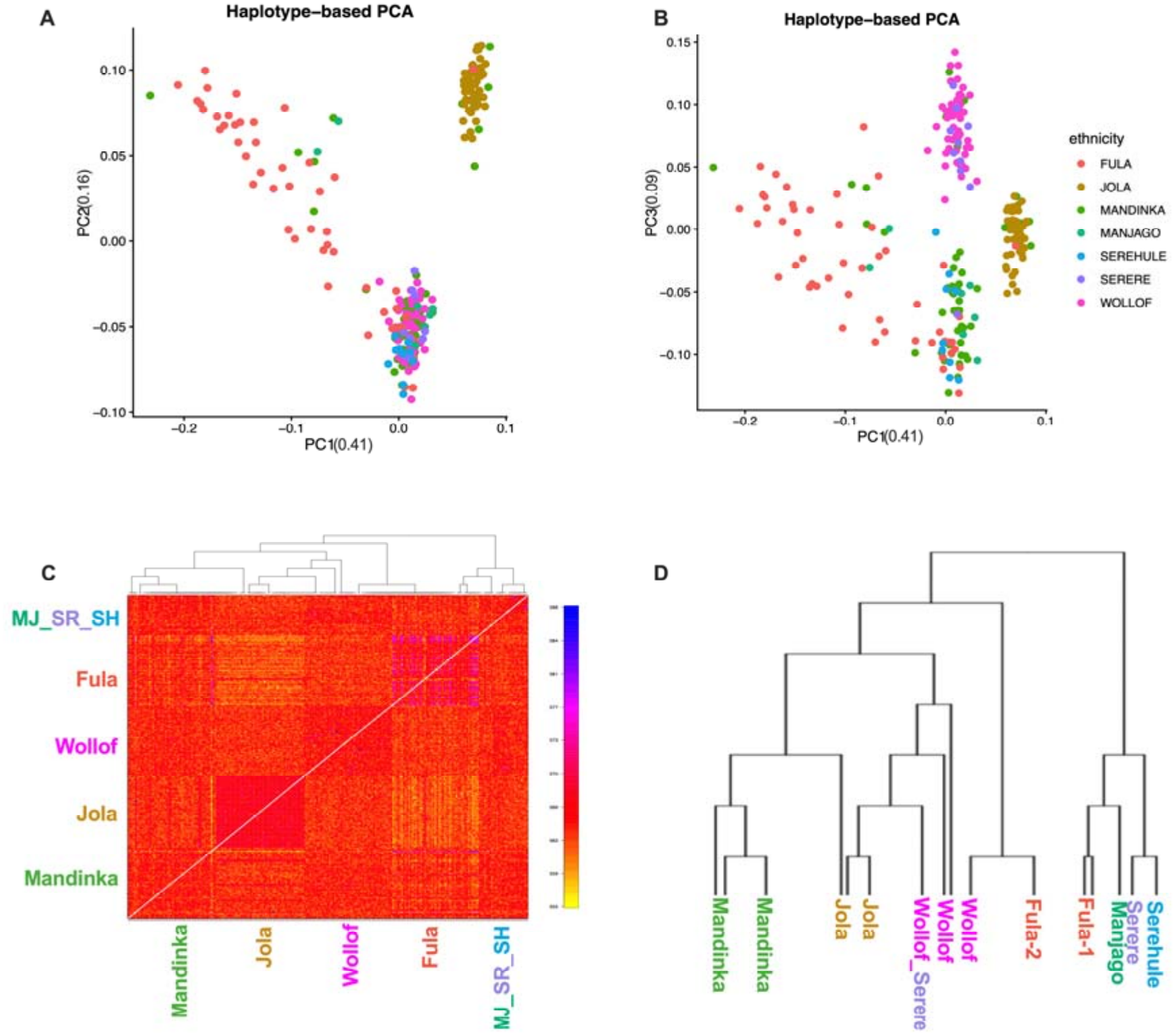
Haplotype-based analysis revealed fine-scale population in the Gambia. A) PC1 versus PC2. B) PC1 versus PC3. PCA was performed on the ChromoPainter co-ancestry matrix of 230 individuals representing the top 10% of the ancestry1 to ancestry5 in Figure 1C from seven ethnolinguistic groups: Fula (n = 50), Mandinka (n = 50), Jola (n = 50), Wollof (n = 50), Serere (n = 10), Serehule (n = 10) and Manjago (n = 10). Each point represents one individual, coloured by self-reported ethnolinguistic group. C) Heatmap of chromopainting chunkcounts (copying vectors) of individuals representing the ethnolinguistic groups. D) Population dendrogram from a fineSTRUCTURE tree file visualised using the custom functions FinestructureLibrary.R. Internal node labels represent Markov Chain Monte Carlo posterior assignment probabilities and rounded to two significant digits providing a measure of confidence in the inferred splits/divergence. MJ (Manjago), SR (Serere) and SH (Serehule).

ChromoPainter modelled each recipient chromosome as a mosaic of DNA chunks ’copied’ from donor haplotypes across the populations, generating copying vectors that summarize donor proportions for each recipient. Haplotype-based PC analysis of copying vectors further revealed distinct Jola from Fula clusters along PC1 and PC2, with other ethnicities clustering together with Mandinka (**Figure 3A**). PC1-PC3 further distinguished Wollof and Serere from Mandinka and remaining ethnicities (**Figure 3B**). Consistent with refinedIBD findings, the coancestry matrix revealed extensive haplotype sharing among Gambian ethnolinguistic groups, with sharing generally more intense within groups than between groups (**Figure 3C**). This pattern is consistent with gene flow among geographically proximate populations, while retaining detectable group-specific genetic structure^1,2^. The Fula showed the strongest within-ethnic haplotype sharing pattern, but least with Jola affiliated individuals.

FineSTRUCTURE-generated hierarchical tree (tree.xml output) from ChromoPainter copying vectors revealed a topology reflecting fine-scale ancestry divergence based on haplotype sharing^22^ (**Figure 3D**). The tree.xml file encodes a dendrogram from agglomerative clustering of the coancestry matrix, where branch lengths reflect the degree of differentiation in the coancestry profiles used for clustering. Four major clades could be distinguished. Three branches of the Mandinkas shared a common clade, together with a subset of Jola. The rest of the Jola clustered with some Wollof. The remaining major ethnolinguistic groups clustered with Fula-2, who branched away from the most distant clade constituting Fula-1, Serere, Serehule and Manjago. The most distant clades from all others constitute the Fula-1, predominantly. This pattern was concordant with the refinedIBD analysis, which showed that Jola individuals shared greater amounts of IBD with some Mandinka, based on both the number and total length of shared segments. The combination of elevated sharing of both long and short IBD segments could be attributed to gene flow occurring over several phases of population history between the two groups.

### Allele and haplotype frequency approaches revealed differentiating genomic loci

Pcadapt identifies SNPs loci that are “outliers” with respect to the overall population structure independent of pre-assignment, *F_ST_* quantifies the proportion of total genetic variance that is due to differences between assigned populations, and hapFLK detects differentiation in haplotype frequencies between hierarchical cluster populations while accounting for LD between variants ^32,33^. Using three complementary approaches: pcadapt, *F*_ST_, and hapFLK^34^, we further identified several genomic regions contributing disproportionately to the sub-structure **(Figure 4A-B).** These methods capture distinct components of genetic differentiation.

**Figure 4:**
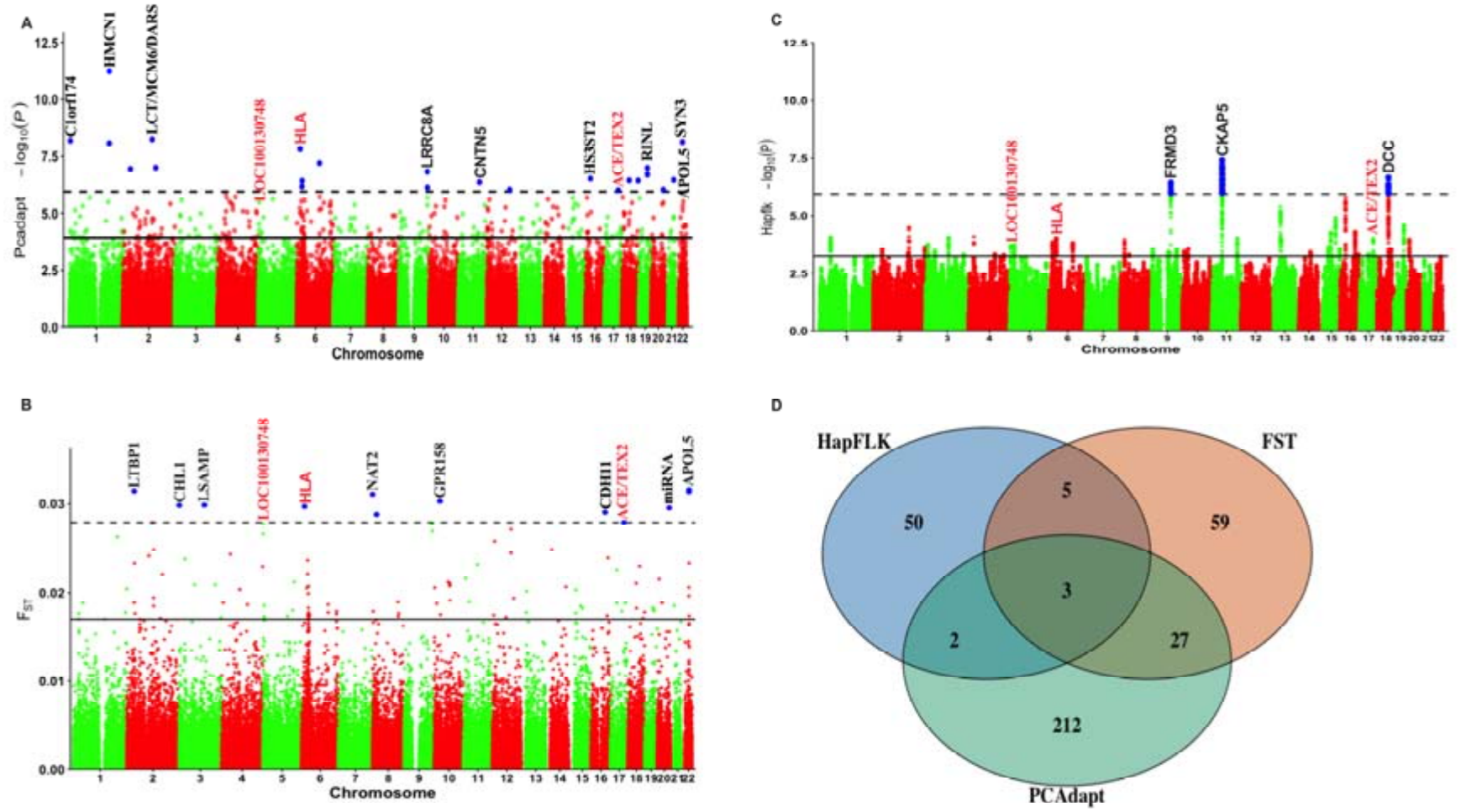
Genome-wide differentiation among Gambian ethnolinguistic groups identifies shared candidate loci across three complementary methods. A) Genome-wide scan for pcadapt outlier P values using the first three principal components from Plink output, B) Genome-wide global *F*_ST_ performed on the general dataset comprising all the seven ethnolinguistic groups. Outliers SNPs with highest *F_ST_* are those contributing significantly to population differentiation, C) Genome-wide hapFLK, a haplotype-based test of differentiation that accounts for population relatedness and hierarchical structure. The Luhya population from Kenya in the 1000 Genomes Project was used as the outgroup to root the hierarchical population tree. D) Venn diagram showing loci that exceeded the 99.9th percentile threshold (0.1%; solid line) in each of the three methods, pcadapt, global *F*_ST_ and hapFLK. Three loci (i.e. signals) detected by all the three methods are discussed in the text.

Pcadapt identified 23 outlier SNPs in 18 genes differentiating defined population clusters (Figure 4A). Overall SNP differentiation was low, with most variants having *F_ST_*<0.01 and the maximum genome-wide value of approximately 0.032 (**Figure 4B**). 115 SNP loci with outlier levels of differentiation (beyond 99.9 percentile: *F_ST_* ≥0.017) were identified across a limited number of genomic regions rather than distributed uniformly across the genome.

These strong *F_ST_* signals, occurred in or near regions coding for *LTBP1*, *CHL1*, *LSAMP*, *NAT2*, *GPR158*, and *APOL5* genes, among others.

HapFLK analysis revealed strong haplotype differentiation across 7 chromosomes (9,11,13,15,16,18 and 19) (**Figure 4C**). The most significant peak was observed on chromosome 11 in a region coding for *CKAP5, ARHGAP1, LRP4-AS1, and CSTPP1*^35–37^ (**Supplementary Data 1)**. The highest value mapped to *CKAP5*, which is expressed in a wide range of cell types and is functionally implicated in cellular growth and development through maintenance of microtubule integrity. Additional candidate segments were detected near *FMRD3* on chromosome 9 and *DCC* on chromosome 18, implicating loci involved in cellular architecture and nervous system development, respectively^38,39^.

Despite differences in the SNP variants identified by individual methods, locus-level comparison revealed convergence across allele and haplotype frequency-based approach approaches. At the 0.1% empirical threshold, three genomic regions contained signals detected by *F_ST_*, pcadapt, and hapFLK (**Table 1**; **Figure 4D**), providing evidence of concordant differentiation across complementary statistical approaches. These regions were located on chromosome 5 (2.0–4.0 Mb), chromosome 6 (28–34 Mb), and chromosome 17 (61–63 Mb), encompassing or extending across the long non-coding RNA locus LOC100130748, the major *HLA* region, and *ACE/TEX2/KCNH6*, respectively. The chromosome 6 signal is particularly interesting because the HLA region has previously been implicated in immune-related adaptation in multiple populations, including populations exposed to infectious disease pressures^4^. The *LOC100130748* locus was implicated in hypertension by a previous GWAS study of African ancestry^40^. *ACE* has a broad range of functions, as the derived allele is associated with higher *ACE* activity and has been linked to adaptations for water/sodium retention in hot, humid climates and thermoregulation^41^

**Table 1:** Genomic loci intersection in the three methods (*F_ST_*, pcadapt and hapFLK) for population differentiation analysis.

| **Chromosome** | **Locus (Mb)** | ***F<sub>ST</sub>*** | **pcadapt** | **hapFLK** | **Genes in region** |
|---|---|---|---|---|---|
| Chr5 | 2.0-4.0 | ⍰ | ⍰ | ⍰ | *LOC100130748* |
| Chr6 | 28.0-30.0 | ⍰ | ⍰ | ⍰ | *HLA genes* |
|  | 30.0-32.0 | ⍰ | ⍰ | - |  |
|  | 31.0-33.0 | ⍰ | ⍰ | - |  |
|  | 32.0-34.0 | - | ⍰ | ⍰ |  |
| Chr17 | 61.0-63.0 | ⍰ | ⍰ | ⍰ | *ACE, TEX2, DCAF7, KCNH6* |

The dotted line marks the 99.99th percentile (0.01%) threshold. Outlier loci beyond the dotted line are annotated with gene names. Genes consistently identified across all three methods are highlighted in red. Loci lacking gene annotations do not overlap any annotated genes.

### Genome-wide scans identify candidate signatures of positive selection enriched in immune and metabolic pathways

We evaluated whether genomic loci showing differentiation among ethnolinguistic groups also exhibited haplotype patterns consistent with recent positive selection. The substantial ethnolinguistic diversity of Gambian populations, with possibility of historical heterogeneity in exposure to pathogens and other environmental exposures, provides an opportunity to investigate candidate signatures of population-specific adaptation acting at local level.

To identify candidate signatures of recent positive selection, we performed genome-wide scan on high quality phased genotype data using iHS on the combined dataset encompassing all the major ethnolinguistic representation^42,43^. At the ethnolinguistic levels, we concurrently applied XP-EHH^44^ for pairwise comparisons between the major Gambian ethnolinguistic groups (Fula, Jola, Mandinka and Wollof) to identify both shared and ethnic-specific candidate signatures of recent positive selection (**Figure 5B; Supplementary Figure 8A–F**). Further details on candidate genomic loci potentially undergoing recent positive directional selection are discussed in the supplementary note 2 in the supplementary file. A prominent region of convergence between iHS and XP-EHH was observed across the MHC on chromosome 6 (**Figure 5**). The Chr6:29–34Mb 5-Mb interval overlapping multiple genes involved in antigen processing, immune regulation, and MHC-associated functions, including *TAP2, BTNL2, NOTCH4, C6orf10/TSBP1, HCP5*, and *MUC22* (**Figure 5A–B**; **Table 2; Supplementary Data 2**). The same broad HLA region was also identified in the population-differentiation analyses using *F_ST_*, pcadapt, and hapFLK (**Figure 4**; **Table 2**). Genes coded for by this 5Mb genomic locus have previously been implicated in immune-related adaptation in African populations and populations exposed to infectious disease pressures^2,4,24,45^. Gene ontology analysis corroborates the biological relevance of this region, showing significant enrichment for antigen processing, presentation of peptide antigens T-cell regulation, inflammatory signalling and host–pathogen interactions (**FDR=1×10^−10^**) (**Supplementary Figure 8B)**.

**Figure 5.**
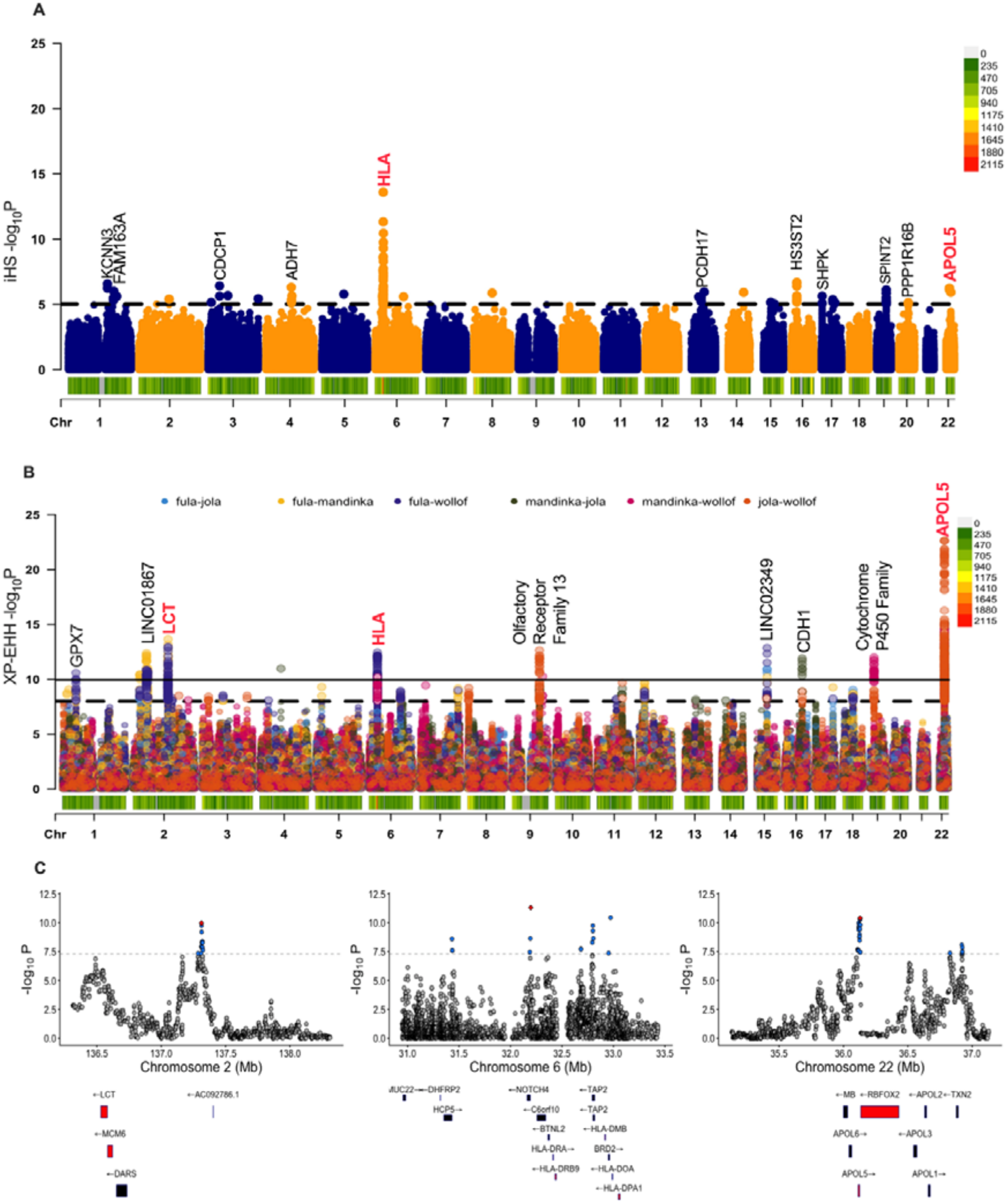
Genome-wide signatures of positive selection across Gambian ethnolinguistic groups. A) iHS statistics of the Gambia population and B) XPEHH statistics comparing major ethnolinguistic groups (i.e. Fula, Jola, Mandinka and Wollof), highlighting shared and mutually exclusive genes in chromosomal regions under selection. C) LocusZoom plot of extreme outlier SNPs on chromosome 2 in the cross-population analysis between Fula ethnolinguistic group and others, SNP with highest iHS score on chromosome 6 in the general population, extreme outlier SNPs on chromosome 22 in cross population analysis score in the Jola ethnolinguistic group and others, showing overlapped and nearest candidate genes under positive selection. Chromosome 2 was detected by allele frequency-based approaches as one of the genomic loci contributing disproportionately to population differentiation. In both A) and B), the horizontal dashed line indicates the empirical significance threshold corresponding to the top 0.1% of the genome-wide distribution. The horizontal solid line indicates the empirical threshold corresponding to 0.01%. Isolated SNPs beyond the defined threshold were not annotated as the analysis was haplotype-based. Genes belonging to the same family (olfactory receptor family 13 genes and cytochrome P450 gene family) were annotated using the family name for simplified labelling. The genes coloured in red were discussed in the main text as they were either detected by both iHS and XPEHH or identified previously in other Fulani populations in Africa^42,49^.

**Table 2:** Candidate genomic loci identified by selection scans in Gambian populations.

| **CHR** | **Region (Mb)** | **iHS** | **XP-EHH Cross Population (ethnicity) Analysis** |  |  |  | **hapFLK** | **Candidate genes** |
|  |  |  | **Fula** | **Mandinka** | **Jola** | **Wollof** |  |  |
|---|---|---|---|---|---|---|---|---|
| 1 | 52.8–53.3 | - | ⍰ | - | - | - | - | *GPX7* |
| 2 | 51.75–52.75 | - | ⍰ | - | - | - | - | *LINC01867*, *ZNF863P*, *Y_RNA* |
| 2 | 136.5–138.0 | - | ⍰ | - | - | - | - | *LCT*, *MCM6*, *DARS*, *ZRANB3* |
| 5 | 2.0–4.0 | - | - | - | - | - | ⍰ | *LOC100130748* |
| **6** | **31.0–33.5** | **⍰** | **⍰** | **⍰** | **⍰** | **⍰** | **⍰** | **HLA genes** |
| 9 | 107.1–107.5 | - | - | - | ⍰ | - | - | Olfactory receptor genes |
| 11 | 46.0–47.5 | - | - | - | - | - | ⍰ | *CKAP5* |
| 15 | 61.9–62.3 | - | ⍰ | - | - | - | - | *LOC100506530* |
| 16 | 68.6–69.0 | - | - | - | ⍰ | - | - | *CDH1* |
| 18 | 50.0–51.1 | - | - | - | - | - | ⍰ | *DCC* |
| 19 | 15.6–16.0 | - | - | - | - | ⍰ | - | Cytochrome P450 genes (*CYP4F3* and *CYP4F12)* |
| **22** | **35.5–37.0** | **⍰** | **-** | **⍰** | **⍰** | **-** | **-** | ***APOL5*-RBFOX2** |

*No signal (-); Signal detected (*⍰)

A second candidate locus on chromosome 22 overlapping the apolipoprotein L (*APOL5*) locus was also identified by both iHS and XP-EHH (**Figure 5A-B**). APOL5 belongs to the broader APOL gene family, several members of which have established roles in innate immunity and host-pathogen interactions, and under natural selection. The most well-characterized member of this family is *APOL1*, which encodes serum protein that kills *Trypanosoma brucei*^46,47^. *APOL5* is less characterised, but has been related to lipid metabolism, cellular homeostasis, or immune regulation rather than the specific trypanosome-resistance mechanisms established for *APOL1*^1,48^.

### Ethnolinguistic group-specific signatures of recent positive selection

Several candidate genomic loci under selection showed enrichment in one or two ethnolinguistic groups only as revealed by cross-population selection analysis. Some of these were not detected in combined iHS of the entire Gambian cohort as signatures restricted to or substantially stronger in a specific ethnolinguistic group may be weak when diverse ethnicities are analysed together.

The Fula ethnolinguistic group exhibited several population-specific candidate selective sweep signals, with the strongest signal located on chromosome 2 (**Table 2, Supplementary Figure 9**). These selective sweeps overlapped genic loci associated with metabolic and dietary adaptation, including *LCT/MCM6/DARS* (**Figure 5C**). Further genome-wide *F_ST_* analysis between Fula-1 and Fula-2 revealed *LCT* locus was one of the differentiating loci, suggesting the *LCT* selection was restricted to Fula-1 based on their ancestral background as revealed by our admixture analysis (**Figure 1C; Supplementary Figure 11B).** The *LCT/MCM6* genomic locus has previously been reported to have shown strong signatures of positive selection in pastoralist Fulani populations in sub-Saharan Africa, consistent with the long-standing association between lactase persistence and milk consumption^5,24,45,50^.

Within the *LCT/MCM6/DARS* locus, iSAFE^51^ prioritised rs309137 within DARS as the variant with the highest inferred probability of being the evolutionary-favoured variant (**Supplementary Figure 10A**). LDlink analysis using the Gambian Western Division (GWD) population in 1000 Genomes data showed that rs309137 was in strong LD with the canonical European lactase-persistence variant rs4988235 (D′ = 1.0, χ² = 33.06, *P* < 0.0001), with the derived rs309137-T allele occurring almost exclusively on the rs4988235-T haplotype. In contrast, the principal East African lactase-persistence variants, including rs41525747, rs41380347, and rs145946881, were monomorphic in the GWD Gambian dataset as well as our Fula dataset^52,53^. Together, these observations are consistent with previous reports proposing the presence of the European lactase-persistence haplotype in Fulani populations in West Africa through historical gene flow from North African populations^6^.

A further example of a group-enriched signal was observed on chromosome 22. Although a candidate selective sweep locus was detected by iHS in combined Gambian analysis, XP-EHH indicated that the signal was strongest and most extensive in the Jola population, and to a lesser extent, in the Mandinka population (Figure 5B-C; Table 2). iSAFE prioritised rs73415714 within RBFOX2 and rs58056328 within APOL5 as candidate evolutionary-favoured variants (**Supplementary Figure 10B)**. These variants were in substantial LD in the GWD Gambian population (D′ = 0.849, R² = 0.534, *P* < 0.0001)^52^. *RBFOX2* encodes a splicing regulator that controls the erythroid-specific splicing switch of protein 4.1R, a red cell membrane protein, suggesting a possible role in erythrocyte biology relevant to malaria^46,47^.

The Wollof population also exhibited group-enriched candidate selective-sweep signals, with several regions involving genes related to immunity, xenobiotic metabolism, and physiological processes (**Figure 5B; Supplementary Figure 11**). Among these, the strongest and the most extensive signals on chromosome 19 overlapped the cytochrome P450 genes family, including *CYP4F3* and *CYP4F12*. These genes participate in lipid and eicosanoid metabolism and xenobiotic processing and have been implicated in inflammatory pathways^54,55^.

Collectively, the extended haplotype homozygosity-based analyses identified both common and ethnic-specific enriched candidate selective signatures in Gambian ethnolinguistic groups. The chromosome 6 *HLA* region represented the clearest example of locus-level convergence across population differentiation and recent-selection analyses. Meanwhile, the Fula-associated *LCT/MCM6/DARS* locus, the chromosome 22 Jola- and Mandinka-associated signal APOL-RBFOX2 locus, and the Wollof-enriched *CYP4F3/CYP4F12* locus illustrate candidate signatures of recent selection that may be more population-specific and consistent with historical adaptation in the Gambia.

### Candidate genomic loci under long-term balancing selection

To investigate signatures consistent with long-term balancing selection in the Gambian population, we performed a genome-wide scan using BetaScan2^56–58^ (Figure 6). This recovered two previously characterised genomic loci under balancing selection: the HLA locus on chromosome 6, a well-established target of pathogen-mediated balancing selection^43,59^, and HBB locus on chromosome 11, located within the broader HBB region^42^, coding for globin genes with canonical signatures of balancing selection. In addition, we identified several novel candidate loci with signatures consistent with long-term balancing selection, including *ART3* and *CXCL11* on chromosome 4, CSMD1 on chromosome 8, long non-coding RNA (LOC100420591) on chromosome 11, intergenic *GCOM1-ALDH1A2* on chromosome 15, *ARHGAP28* on chromosome 18, and zinc finger protein genes such as *ZNF331* on chromosome 19. These loci encompass immune and defence-related genes (*ART3-CXCL11, CSMD1*)^60,61^, neuronal circuit development and structural genes (*GCOM - ALDH1A2, CSMD1*)^62^, and regulatory or signalling genes (*ARHGAP28 and ZNF331*)^63^.

**Figure 6.**
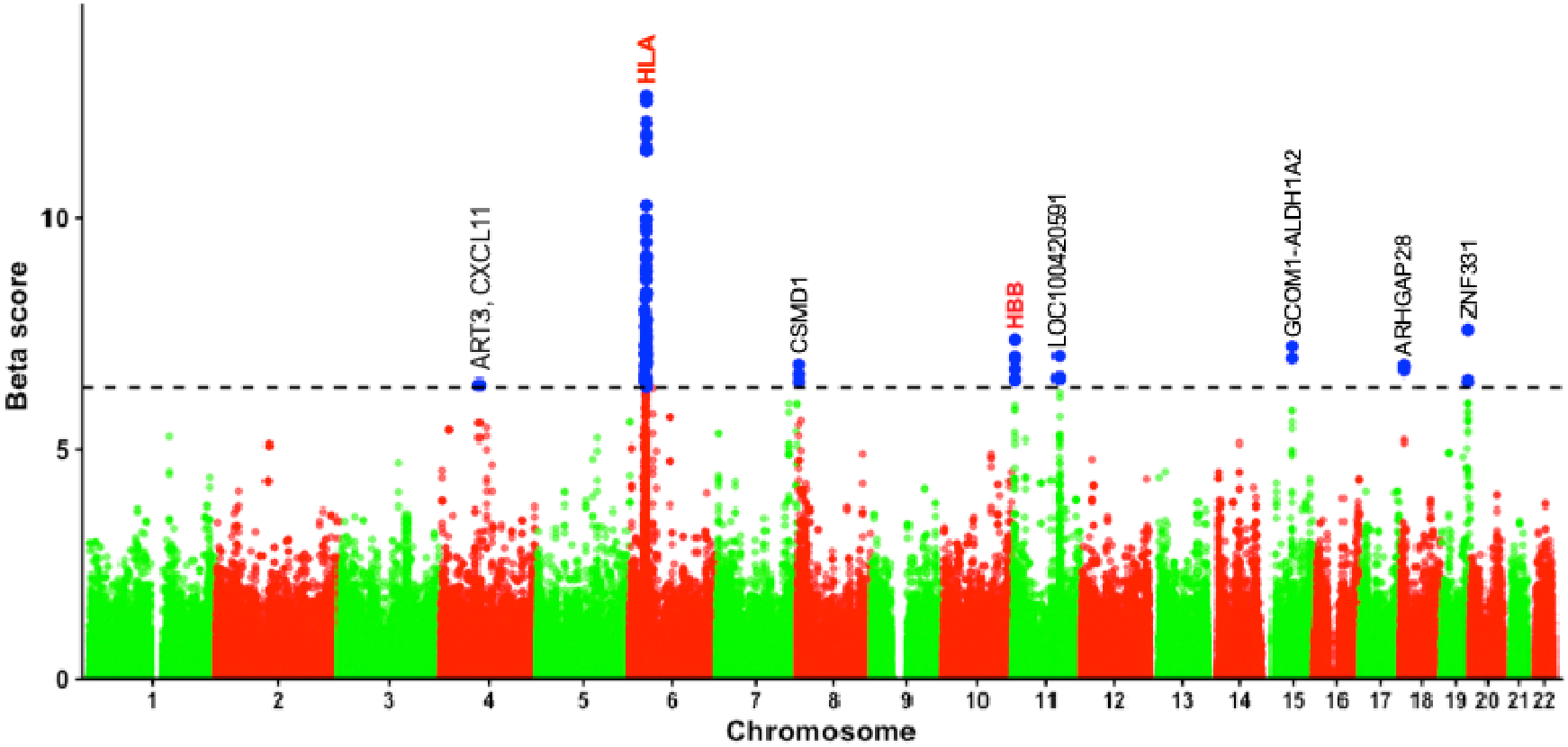
Evidence for long-term balancing selection for both classical and non-classical candidate genomic loci in Gambian populations. The BetaScan2 statistic was applied to the post-QC, phased genotype dataset of ethnolinguistic groups (n=4586) across autosomes 1–22. Genome-wide distribution of Beta score by chromosome. The *y*-axis shows the Beta score, and the *x*-axis shows genomic position. The horizontal dashed line at 6.0 marks the empirical 99.99th percentile (0.01%) threshold for strong candidates. Genes overlapping SNPs above this threshold are annotated and highlighted as outlier candidates potentially maintained by long-term balancing selection. In addition to the classical loci overlapping *HLA* and *HBB* regions (coloured red) that are consistent with long-term balancing selection, the scan identified several non-classical candidate signals.

Although these signals require independent functional and population-genetic validation, their distribution across distinct genomic regions suggests that balancing selection in Gambian populations may extend beyond the classical HLA and HBB loci to a broader set of biological pathways.

Of particular interest was the chr4:76955069–76955519 interval, which contains variants rs10003382 and rs13130018 that showed the highest BetaScan2 values in this locus, attaining a maximum score of 6.39. The variants were predicted to be expression quantitative trait loci (eQTLs) of both *CXCL11* and *ART3* in the pancreas and whole blood, suggesting a possible regulatory mechanism in the selected tissues^64,65^. *CXCL11* is an inflammatory chemokine that primarily signals through *CXCR3* and contributes to T-cell recruitment. rs10003382 has previously been reported to have a low allelic frequency in HIV-1 elite controllers than progressors, provide a possible link to immune phenotype among Gambia population^66^.

## Discussion

This study presents a fine understanding of the population structure of ethnolinguistics groups in The Gambia, essential for accurate population stratification in future large-scale case-control genome-wide association studies as well as candidate genetic studies^8^. This adds to previous analyses of Gambian populations within the 1000 Genome Projects together with other African populations, shedding light into genomic diversity in Africa shaped by historical events and gene flow^2^.

Analysis of genome-wide genotypes from seven Niger-Congo-speaking ethnolinguistic groups showed low overall differentiation (FST 0.000 to 0.005, excluding the Fula-1 cluster), with genetic distances broadly mirroring ethnolinguistic affiliation. Fula-1 and Jola were the most distinct from each other (FST up to 0.017) and formed separate clusters, whereas most other groups, particularly the Mandinka, showed more heterogeneous ancestry. This low differentiation is consistent with substantial historical gene flow and shared ancestry among these groups, possibly reflecting past migrations and geographic proximity within the smallest country in West Africa. Despite this proximity, haplotype sharing improved population resolution and shows that geographic proximity does not result in genetic homogeneity, and the differences observed may reflect distinct demographic histories. Dating the admixture events between Gambian ethnolinguistic groups will require further study.

The Gambian Mandinka population was the most locally admixed, sharing ancestry components across all ethnicities, most likely due to extensive gene flow with neighbouring groups. The Gambian Mandinka, widely regarded as among the earliest inhabitants of The Gambia, belong to the broader Mandé ethnolinguistic group within the Niger-Congo language family, one of the largest in West Africa^67^. Historical accounts place their migration into the region from the Manding Empire during the thirteenth century, and in The Gambia, they are predominantly distributed along the River Gambia, where livelihoods have traditionally centred on agriculture and fishing^68^. The extensive genetic overlap between Mandinka and the other Gambian ethnolinguistic groups is consistent with reported Mandinka admixture in populations from Senegal^69^. This pattern likely reflects sustained haplotype sharing shaped by endogamy, exogamy, cohabitation, and long-term geographic proximity, as well as the historical demographic prominence of the Mandinka in coastal Gambian communities. Despite this overall admixture, fineSTRUCTURE identified a distinct Mandinka subset, evidence of a limited homogeneous genetic core persisting within the population amid ongoing gene flow. Overall, these results indicate that Mandinka history and demographic connectivity have played a central role in shaping the fine-scale genomic landscape of populations in The Gambia.

In contrast to the Mandinka, the Fula group–a well-studied ethnolinguistic group described in the many publications^6^– formed the most distinct group, clustering separately from other ethnicities with low levels of admixture^48,69^. However, the Fula-speaking populations represented two Fula sub-populations (described as Fula-1 and Fula-2), indicating that they represent a heterogeneous population but with strong co-ancestry between the sub-groups relative to others. The sub structure of the Gambian Fula into Fula-1 and Fula-2^2–4,6^ is consistent with long-standing hypothesis that the Fula originated in the lower basins of Senegal and Gambia as a results of admixture between Afroasiatic-speaking populations (i.e. Berbers), and the Serere and Wollof, which could explicate the two populations observed^6,70^. Fula-speaking population are distributed broadly across the Sahel, spanning West to Central Africa. Previous studies based on nuclear genomic variation present a complex Fulani population history involving shared ancestry with Afroasiatic-speaking populations and admixture with Niger-Congo-speaking populations generating a west-to-east cline as they migrated across the Sahel^24,49^. The sub-structure observed here represent a finer-scale Senegambia expression of a broader history, in which a shared Fula ancestry has been modified by local geneflow and settlement history.

FineSTRUCTURE dendrogram shows early divergence of one sub-group of Fula (Fula-1) with Serehule and Manjago, indicating more recent local gene flow, while maintaining the shared broader Fula background. The Fula-2 group is genetically close to the other ethnolinguistic groups in the Gambia. Given the broad distribution and pastoral nomadic lifestyle of Fulani, it is also possible that one of the groups may have a recent ancestry originating from outside the Senegambia region^70^. However, the clustering is not direct evidence that the Serehule and Manjago are the major immediate sources of Fula admixture, as the censored samples from these groups were small and they could be serving as proxies for ancestry components of earlier settlers distributed more broadly across western Senegambia and Guinea-Bissau. Southern Senegal and Guinea-Bissau separates The Gambia from the Republic of Guinea, which is home to some of the largest pastoralist Fula-speaking communities in West Africa^6^.

The Jola population showed clear but modest genetic differentiation from the Fula-1, with the strongest pairwise *F_ST_* observed between these two groups *F_ST_*=0.017 while maintained a weak differentiation from other ethnolinguistic population in the Gambian. This pattern was evident in both ADMIXTURE and IBD analysis, where Jola displayed enrichment for a distinct ancestry component, and fineSTRUCTURE, where they formed a relatively basal and genetically cohesive cluster. A subset of Jola individuals also grouped closely with Manjago, consistent with previous Y-chromosome evidence of affinity between Felupe-Djola and Papel/Manjago populations in Guinea-Bissau^48^. Historical and oral traditions further suggest that Jola-related groups, including Felupe-Djola and Baiote, may trace part of their ancestry to movements from Sudan or eastern Africa during the 15th–16th centuries, a narrative that has been interpreted alongside deep-rooting paternal lineages such as A-M91 and E2/E3*-PN2 and mtDNA lineages with eastern or central African affinities^48^. In the present study, the relative genetic distinctiveness of Jola from Fula-1 is more plausibly explained by a combination of geographic isolation in the coastal Foni belt and Casamance regions, and reduced gene flow, rather than by a model of discrete origin. This interpretation is also consistent with broader west–east Sahelian clines of African population structure reported in recent studies, in which Fulani-related groups often reflect Sahelian pastoral ancestry whereas Jola-related groups retain stronger coastal and local ancestry components^8,70^.

The pairwise *F_ST_* between Wollof and Serere was effectively zero, indicating that they share a substantial proportion of recent ancestry and have experienced extensive gene flow. This pattern is consistent with historical accounts that describe Wollof ethnogenesis as a gradual process shaped by contact, mixture, and social transformation involving Serere and neighbouring populations^68^. Taken together, the low *F_ST_* and concordance between model-based clustering, haplotype sharing, and population differentiation corroborate the genetic proximity of Wollof and Serere, supporting the social heterogeneity and genetic continuum within the Senegambian.

Genome-wide selection scans in the Gambian population revealed signatures consistent with selective sweeps overlapping genes enrich in immune, metabolic and environmental-response pathways. The prominence of immune-related genes in both positive and balancing selection analysis is consistent with the well-established role of infectious disease as a powerful selective force across Africa, whereas signals in metabolic genes and stress-response loci are consistent with additional adaptation to local dietary and environmental pressures. These patterns broadly recapitulate findings from previous genome-wide selection studies in West Africa, which have repeatedly highlighted immune and infection-related genes as targets of natural selection^1,45^. However, the specific sets of genes under evolutionary pressure differed in several respects. For instance, the haplotype spanning ART3 and CXCL11 genes that play prominent role in inflammatory response could potentially be under balancing selection in the Gambia, a signature never reported in other balancing selection studies^24,42^. Hence, further studies and subsequent functional validation are needed to delineate their role in evolution and infections. Greater confidence was assigned to loci such as HLA on chromosome 6 and, a novel locus, APOL gene family on chromosome 22 showing concordant evidence across complementary statistical approaches. The cross-population analysis signals spanning LCT and other metabolic genes in Fula (Fula-1) is consistent with adaptation associated with dairying and pastoralism, while the enrichment of APOL-RBFOX2 loci in Jola could be attributed to selection driven by infectious diseases in adaptation to coastal environments or exposure to a lipid-rich dietary food from coastal sources^43,70–72^.

Fine-scale population structure has potential implications for genetic epidemiology and population-based clinical intervention studies^3,4,7,8^. In The Gambia, a country that has been a hub for large-scale population-based association and interventions studies of global relevance^10–12,16–18,73^, accounting for ancestry and relatedness maybe relevant to reduce confounding in future association and pharmacogenomic studies. However, further studies such as simulation study are needed to quantify the effects of fine-scale genetic structure in the large-scale studies. Our findings also suggest the development of Gambian-enriched reference panels, which may improve imputation, variant interpretation and the identification of disease-relevant alleles under-represented in non-African reference datasets. The enrichment of candidate selection signals in immune-related regions, including the HLA and APOL-RBFOX2 regions, is consistent with the strong influence of infectious disease on human genomic variation and nominates plausible loci for future studies of susceptibility, immune response and treatment outcomes.

## Limitations

Despite the detailed dissection of population structure within this setting, several limitations should be acknowledged. First, ethnicity was self-reported, based on the ethnic background of both parents; however, in The Gambia, ethnic identity is often patrilineally assigned, and inter-ethnic marriages may produce individuals with mixed ancestry that is not fully captured by self-reporting ethnicity. Nevertheless, our findings demonstrate clear fine-scale population structure that could have important consequences for GWAS by increasing the risk of false-positive associations if not properly accounted for. Second, the hospital-based recruitment strategy may have introduced bias toward individuals with severe malaria or other morbidities, which may have enriched disease susceptible background. However, we believe this represent<u>s</u> each ethnicity in The Gambia and increased robustness of our selection scans by applying multiple complementary methods, including pcadapt, SNP-based *F_ST_*, iHS, and XP-EHH, ^43,72,74^ to identify genomic signatures supported across approaches. Third, the absence of administrative-region data prevented us from examining geographic clustering or aligning individuals by place of origin, which should be incorporated into future studies.

Finally, the data used included only SNPs, while structural polymorphism may also be shaping structure and adaptation in populations. Future studies could incorporate additional genomic technologies, particularly long-read sequencing to improve the detection of structural variants and likely provide an even higher-resolution view of Gambian population structure beyond SNP-based analyses.

## Methods

### Data Sources

We analysed genome-wide genotype data from 6,005 individuals from The Gambia, generated on the Illumina Omni 2.5M array. The data came from two sources: (i) MalariaGEN Consortial Project 1, a case–control study of severe malaria that included Gambian individuals [specify: cases, controls and/or trio members, N = X], and (ii) the Gambian Genome Variation Project (GGVP), a collaboration of the MRC Unit The Gambia at LSHTM, the Wellcome Sanger Institute, the MRC Centre for Genomics and Global Health at the University of Oxford and the MalariaGEN Resource Centre. GGVP samples were collected as family trios from the Fula, Jola, Mandinka and Wolof ethnolinguistic groups, with population labels recorded as GWF, GWJ, GWD and GWW. The GGVP Omni 2.5M genotypes (release version 1, April 2019; README version 3, January 2020) are aligned to GRCh37 on the forward strand and comprise 2,331,907 SNPs. We used the same genome build (GRCh37) for the MalariaGEN data. After removing related and duplicated individuals, 4,586 unrelated individuals with self-reported ethnolinguistic information were retained for analysis. [Add: how relatedness was defined, the IBD threshold and the QC filters.]

We analysed genome-wide genotype data from two sources. (i) The Gambian Genome Variation Project (GGVP), a collaboration of the MRC Unit The Gambia, the Wellcome

Sanger Institute, the MRC Centre for Genomics and Global Health (Oxford) and the MalariaGEN Resource Centre, comprising (n=505) individuals from four ethnolinguistic groups: Mandinka (n = 99), Jola (n = 98), Fula (n = 92) and Wollof (n = 98), including the 1000 Genomes Gambian Western Division (GWD) Mandinka (n=118). (ii) The MalariaGEN severe malaria dataset (n = 5,500), archived at the European Genome-phenome Archive (EGA), comprising Gambian children with severe malaria and population controls recruited for a malaria susceptibility study. All samples were genotyped on the Illumina Omni 2.5M array and were processed with the same genotype-calling pipeline. Genotypes were on GRCh37, so no liftover was performed. The two datasets were merged with PLINK 2.0.

### Data Merging, Quality Control Steps and Data Preparation

The accessed VCF files were downloaded from the EGA, and Gambia Genome Variation Project (all mapped to the GRCh37 reference genome). Data merging and all quality-control steps were performed using PLINK 2.0 (www.cog-genomics.org/plink/2.0/) ^75^ and bcftools^76^. The genotype datasets were on GRCh37 build hence no liftover was performed. Variants were removed if they met any of the following: missingness (call rate <95%), Hardy–Weinberg equilibrium test *P*<1×10 , MAF <1% and palindromic SNPs status with strand ambiguity (A/T or C/G SNPs), restricted to array-based data.

Samples were excluded based on the following criteria: Call rate <95% across variants, heterozygosity deviating from expectations under neutral population models and high sample-wise missingness (individual-level missingness rate above 5%) and for pair. Further, samples without ethnicity information in the metadata were also removed for downstream analysis. To minimize potential confounding due to cryptic relatedness and familial structure, related individuals were identified and excluded using kinship-based filtering implemented in PLINK 2^75^. Pairwise kinship coefficients were estimated using the KING-robust method implemented in PLINK2, and one individual from each pair with estimated kinship coefficients exceeding 0.0884 was removed using the --king-cutoff 0.0884 option. This threshold approximately corresponds to second-degree relatedness (e.g., grandparent–grandchild, avuncular, or half-sibling relationships). In a parallel analysis, relatedness filtering was also performed using the PLINK *--rel-cutoff* 0.125 option, which excludes one individual from pairs exceeding a relatedness threshold of 0.125, similarly corresponding to approximately second-degree relatives. At the end of the QC, we generated a parallel dataset of unrelated individuals.

#### LD pruning

Genome-wide LD pruning using PLINK 2.0 ^75^ was performed to generate a set of approximately independent SNPs for PCA and ADMIXTURE inference downstream analysis. Depending on the stringency of the pruning step, pruning was carried out with an *r²* threshold of 0.2, a window size of 50 base pairs, and a step size of 10 base pairs.

#### Strand alignment and array-specific adjustments

For array-based data, strand alignment was harmonized with respect to the 1KG reference panel using Wrayner’s script HRC-1000G-check-bim.pl, downloaded from https://www.strand.org.uk/tools/toolsContent.html to resolve ambiguous A/T and C/G SNPs and to align strand orientation across datasets.

#### Ancestry-agnostic QC and within-strata checks

Following PCA and ADMIXTURE-based clustering, we performed ancestry-agnostic QC to refine genetically distinct clusters prior to fine-scale population-structure and demographic analyses. Within each resolved cluster (e.g., district or ethnolinguistic group), sample and variant missingness, as well as Hardy–Weinberg equilibrium, were recomputed to ensure that no residual technical artifacts biased downstream population-genetic inferences.

#### Phasing

phasing was performed using Beagle^77^ within a singularity containerized environment. Prior to phasing, palindromic SNPs such as C/T and A/T that were problematic SNPs were excluded. Subsequently, exact duplicate SNP records were removed using *bcftools norm* with the -d snps option, ensuring that only the first occurrence of duplicated variant positions was retained. The resulting VCF files were indexed using *tabix* to facilitate efficient downstream access and processing. Beagle performs statistical phasing by modelling haplotype patterns using a hidden Markov model (HMM). We employed beagle formatted 1KG phase 3 reference panel in build 37 (https://bochet.gcc.biostat.washington.edu/beagle/1000_Genomes_phase3_v5a/b37.vcf/) to enhance the phasing accuracy which was from the log file outputs. The phased output files generated by Beagle were subsequently used for downstream population genetic and selection signature analyses.

#### Ancestry-informative markers (AIMs)

AIMs are groups of independent markers such as SNPs and Microsatellite with highest informativeness for population structure and ancestral inference analysis^78^. In this study we leverage the genome-wide genotype datasets to identify the highly informative SNPs markers using *F_ST_* statistics and WinPCA inversion polymorphism79, one of the statistical approaches proposed by Roseberg et al.^30,78^. We derived a set of AIMs for SmartPCA and model clustering analyses by first estimating per-SNP pairwise *F_ST_* across all ethnic comparisons using scikit-allel ^80^. We then selected the top 10% most differentiated SNPs, applied a minor allele frequency filter of at least 5%, and performed linkage disequilibrium pruning with PLINK 2.0 ^75^ *--indep-pairwise* using a 100kb window, a step size of 5, and an *r*^2^ threshold of 0.1. After the pruning, 114,333 AIMs remained from an initial 1,066,461 variants, with 952,128 SNPs removed due to correlation.

#### PCA and *F_ST_* analysis

using the AIMs, the first measure of genetic differentiation was conducted with principal components analysis that captures of axes of genetic variation, using smartPCA implemented in EIGENSOFT (https://github.com/chrchang/eigensoft/blob/master/EIGENSTRAT/README). The first 10 principal components were computed while maintaining all the default settings. For pairwise *F_ST_* , pairwise Hudson *F_ST_* was computed by running *smartPCA* in “FST only: YES” mode implemented in EIGENSOFT. The results were visualized with heatmap function in R^81^.

Additionally, we also used vcftools ^82^ based on Weir and Cockerham algorithm to generate pairwise *FST* .

#### IBD segment detection

We inferred genomic segments shared IBD between pairs of haplotypes using RefinedIBD (version 17Jan20)^83^. Unsing Beagle HMM model, RefinedIBD detects IBD in two stages: an initial screening step based on shared haplotype matching (GERMLINE) to identify candidate segments, followed by a probabilistic refinement step that evaluates the likelihood that each candidate represents true IBD rather than chance haplotype sharing. The final adjustment to refinedIBD output was computed by extracting the length(cM) ≥2 and score ≥3 for downstream analysis. UMAP and admixture-like plot were constructed from the IBD segment length (cM) output. The extent of inbreeding among the ethnolinguistic groups was examined by EMIBD9.

#### Model-based and haplotype-based clustering

to estimate the ancestral proportion distribution pattern in the population, we used an unsupervised clustering algorithm implemented in ADMIXTURE (v1.4.0)^29^, which is a model-based program utilising maximum likelihood approach for estimating ancestral coefficients from our 114,333 AIMs for each unrelated individuals in our dataset. Cross validation step was added to choose optimal K, a K with lowest cross validation error. Pophelper ^84^ was used to visualise the ancestral proportions pattern for each ethnicity. We further proportionate the ancestral proportion of each ethnicity at the optimal K with lowest CV error (K=5) using a bar plot in ggplot R package.

To resolve the population structure at a fine-scale level, we performed haplotype-based clustering using ChromoPainter → fineSTRUCTURE^22^. We converted beagle phased VCF to chromopainter format using *impute2chromopainter.pl* conversion script (https://people.maths.bris.ac.uk/~madjl/finestructure/toolsummary.html) and haplotypes were reconstructed using recombination rate information in downloaded genetic map (https://bochet.gcc.biostat.washington.edu/beagle/genetic_maps/). These recombination maps were formatted for ChromoPainter compatibility using the *convertrecfile.pl*(https://people.maths.bris.ac.uk/~madjl/finestructure/toolsummary.html).

Haplotype painting and population structure inference were performed using fineSTRUCTURE^22^ to generate coancestry matrix. *fs.plot.finestructure* in FinestructureLibrary.R adapted from (https://people.maths.bris.ac.uk/~madjl/finestructure/finestructureR.html) was used to visualise the population dendrogram.

Bayesian clustering and fine-scale population structure inference were performed using fineSTRUCTURE based on the ChromoPainter coancestry matrix (chunkcounts.out). Markov Chain Monte Carlo (MCMC) sampling was conducted using 100,000 burn-in iterations followed by 100,000 sampling iterations to estimate population clustering and shared ancestry patterns among individuals. Sampling was performed at intervals of 1,000 iterations to reduce autocorrelation between successive samples. Additional tree refinement and maximization steps were implemented using the -X and -Y options to improve convergence and optimize hierarchical clustering of inferred populations. The resulting MCMC output was stored in XML format (.tree.xml) for downstream visualization and interpretation of fine-scale genetic structure.

#### Genome Scan for Signature of Selection

To identify signatures of positive selection in the Gambian population, we employed haplotype-based methods (iHS, hapflk and XP-EHH), population-differentiation-based method (pcadapt) and frequency-based method (SNP-based *F_ST_* scan)^71,72,74^. Using Selscan^44^, iHS score was calculated for the ancestral (0) and derived (1) haplotypes via trapezoidal quadrature, offering a standardized measure of the decay in EHH around a specific point (e.g. a SNP) from the derived allele relative to the ancestral allele. In addition to iHS, Lewontin–Krakauer *F_ST_* outlier test (FLK) and HapFLK were employed to detect genetic loci under strong selective pressure by identifying outliers in the variance of *F_ST_* (fixation index) across loci, while accounting for complex demographic histories^34^. After cross-validation with fastPhase^4^, K=15 cluster was used and population tree rooted on Luhya population in 1000 Genome Project. We further computed cross population EHH (i.e. XPEHH) to identify signatures of positive selection based on haplotype patterns between six ethnicities pairing to yield XPEHH scores. A human reference GRCh37 genetic map with cM units in PLINK format (https://bochet.gcc.biostat.washington.edu/beagle/genetic_maps/) were used to identify the physical map of the variants in the genome. Finally, the unstandardized scores were normalized in 100 frequency bins across the entire genome. The outlier genomic loci mapped to genes or near-by genes using biomart R package^85,86^ (server: https://grch37.rest.ensembl.org, ext: “/overlap/id/ENSG00000157764?feature=gene”) were retrieved and analysed. Following selection scan, we performed iSAFE^51^ analysis to statistically delineate SNPs favoured by evolution in the selective sweep.

#### BetaScan2 analysis

We scanned the autosomes for signatures of balancing selection using BetaScan2^56^, which computes a local β statistic sensitive to the excess of intermediate-frequency alleles expected under long-term balancing selection. Initially, for each chromosome (1–22), per-sample VCFs were converted to allele-count format aided by glactools^87^ to generate a genotype-likelihood folded BetaScan2 input format. We ran BetaScan.py with the -fold option to obtain per-SNP β scores, and concatenated the 22 chromosome-specific output files into a single genome-wide score file for downstream analyses and visualisation using R studio^81^.

#### Pcadapt and global *F_ST_* scan

Following rigorous data QC, we performed genome-wide scans for loci under high genetic differentiation using PCAdapt ^33^, an R-based package that detects selection outliers from principal component analysis of allele frequencies among populations. In parallel, we conducted an SNP-based *F*_ST_ scan using scikit-allel ^80^ to identify markers with elevated differentiation between population groups. Outlier loci identified by both approaches were visualized along the genome using Manhattan-style plots generated with ggplot2 ^88^, highlighting candidate driver regions associated with strong population-structure signals.

#### Annotation and Visualization & Reporting

biomaRt, R software packages such as tidyverse were employed for data visualisations of plots including PCA/Admixture plots (coloured by regions or self-identified ethnicities), Manhattan plots for *F_ST_* or selection scores, Cluster dendrograms (e.g., fineSTRUCTURE), and Circos Manhattan plots^89^. Gene ontology pathway analysis was performed using clusterprofiler in R.

## Acknowledgement

This publication uses data from the Gambian Genome Variation Project, a collaboration of the MRC Unit in The Gambia, the Wellcome Sanger Institute, the MRC Centre for Genomics and Global Health at the University of Oxford, and the MalariaGEN Resource Centre.”

## Conflict of Interest

All the authors declare no conflict of interest.

## Data availability

The GGVP genome-wide genotype and sequence data are available under open access through the MalariaGEN resource page (https://www.malariagen.net/resource/25) and the International Genome Sample Resource (https://www.internationalgenome.org/gambian-genome-variation-project/). The MalariaGEN Consortial Project 1 genotype data are available under managed access through the European Genome-phenome Archive [EGAD00010001738], subject to approval by an independent data access committee.

## Code Availability

All software and analysis code is publicly available. Codes for the analyses and figures are available through GitHub (https://github.com/mrcg-mpb/Gambia_Population_Genetics.git).

## Notes

https://malariagen.net/data_package/gambian-genome-variation-project-open-access-data/

### Competing Interest Statement

The authors have declared no competing interest.

