## Supplementary File for "Haplotype-based analyses reveal fine-scale population structure and candidate signatures of selection among ethnolinguistic groups in The Gambia"

**Mustapha Dibbasey: lshmd4@lshtm.ac.uk**


#### Supplementary Note 1: Populations, structure analysis from PCA and $F_{ST}$ and model-based clustering using ancestral informative markers (AIM)

Populations:

Genetic data from seven major ethnicities were accessed for downstream analysis. These included the Fula (N=1028, 17.1%), Mandinka (N=1893, 31.5%), Jola (N=845,14.1%), Wolof (N=878, 14.6%), Serere (N=50, 0.8%), Serehule (N=47, 0.8%), Manjago (N=47, 0.8%) and Others (N=1217, 20.3%) (Supplementary Figure 1). The Others (N=1217, 20.3%) were filtered out in the downstream analysis due to the absence of any ethnicity identifier. These populations have been described previously in Muminatou et al[1-3].

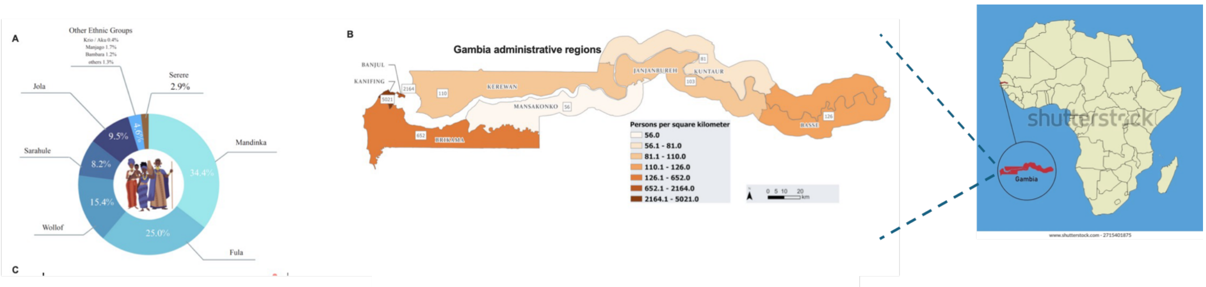


**Supplementary Figure 1**. Ethnic distribution of participants from The Gambia shown panel A. Panel B shows the map of The Gambia, the smallest country in mainland Africa located in the far-West Atlantic coast of Africa, within the country of Senegal.

#### Population structure of Gambian population groups

Initial description of the study population applied two measures of genetic differentiation: PCA and $F_{ST}$. Samples with strongly negative $F$ values were suggestive of excess heterozygosity and were considered potential contamination outliers and removed. Overall, the dataset appears suitable for downstream analyses after excluding 202 individuals exceeding the predefined QC thresholds. Following rigorous quality control (QCs) at SNP level, 2335462 markers passed the QCs to perform PCA that capture a population structure mirroring ethno-linguistic affiliation (**Supplementary Figure 2**).

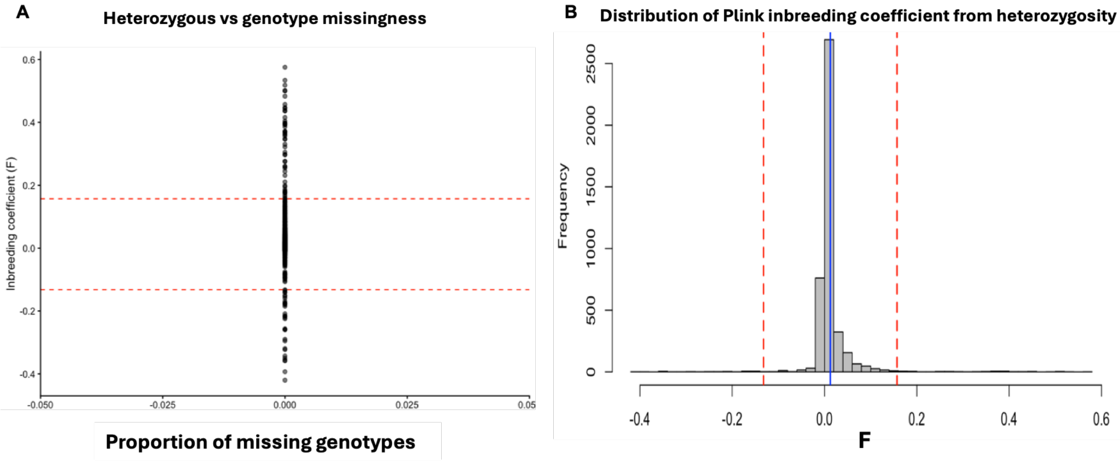


**Supplementary Figure 2. Sample-level heterozygosity and missingness quality control.** Sample missingness and inbreeding-coefficient (F) distributions. Most samples showed low missingness and F values centred near zero. The distribution’s positive tail reflects increased homozygosity arising from autozygosity, cryptic relatedness or population structure; these possibilities cannot be distinguished from this plot alone. Samples exceeding prespecified QC thresholds in red dotted lines were excluded.

To improve the resolution of the separation on the PCA axes, we performed PCA based on 114,333 highly informative SNPs knowns as ancestry informative markers (AIMs) that are polymorphic, and with Hudson $F_{ST}$ greater than 0.005 and minor allele frequencies greater than or equals to 5% (see method on AIM selection)[4] (**Supplementary Figure 3)**. Despite no further separation was captured by this approach, PCA-based on genome-wide SNPs showed broad overlap among Mandinka, Wolof, Serere, Manjago, and Serrahule individuals, while Fula and Jola exhibited partial separation along the PC1 and PC2 axes. The first two PCs explained 41% and 16% of the total variance, respectively, indicating that most variation was shared across groups. Fula individuals appear more separated along the PC1 axis, while Jola show more dispersion along the opposite direction of PC1, whereas Mandinka, Wolof, Serere, Manjago, and Serrahule overlap extensively. However, the third axis of variation defined the separation of Wollof ethno-linguistic group from the rest of the populations. All ethnicities showed cline to central cluster that harbours ethnically admixed population which reflect long-standing cohabitation in the Gambia. Notwithstanding, within each ethnic group, we also observed individuals who were more genetically distinct and tightly aligned with their self-reported ethnicity, especially among Jola, Fula and Wolof.

To complement our dimensionality reduction-based approach, we computed a pair-wise $F_{ST}$ measure of genetic differentiation using smartPCA in the EIGENSOFT package[5] (**Supplementary Figure 4C**). The pairwise $F_{ST}$ was generally low across ethnic groups, ranging from 0.000 to 0.005, indicating significant admixture and geneflow between these ethnicities given their close geographically proximity (**Supplementary Figure 4C**). The smartPCA Hudson pairwise *FST* was employed due to its robustness with disproportionate sample sizes across the populations[6]. Hudson *FST* matrix showed the highest values involving Fula versus Jola (Hudson *FST* =0.005) and Fula versus some other groups, but all FST estimates remain small (**Supplementary Figure 4C**). Overall, these results indicate high levels of shared genetic background with subtle structure that may reflect recent common ancestry, endogamy practice, or local demographic history[7,8].

Despite only a marginal reduction in CV error between $K = 4$ (0.60826) and $K = 5$ (0.60820), the lowest CV error was observed at $K = 5$, capturing subtle within-group heterogeneity across all ethnic clusters **(Supplementary Figure 4A).** At K = 5, distinct dominant ancestry components were apparent: for instance, Fula were enriched for Ancestry 4 (≈ 31%) while Jola for Ancestry 5 (≈ 42%) (**Supplementary Figure 4B**). In contrast, the Mandinka displayed no dominant ancestry component, demonstrating an extensive admixture and gene flow from neighbouring ethno-linguistics groups as supported by refinedIBD analysis (**Supplementary Figure 6, Supplementary Figure 7**). Unlike all other ethno-linguistics groups, we observed a consistent separation of Fula groups in K=3 which is consistent with intra-ethnic group sub-clustering revealed by within-ethnicity principal components 1 and 2 (**Supplementary Figure 5 Fula panel**); we separated the two groups as Fula-1 and Fula-2 based on the ancestral proportion genetic background only and performed a Hudson pairwise $F_{ST}$ (**Supplementary Figure 4C**). The analysis showed Fula-1 to be highly divergent group and differentiated from other ethno-linguistic groups with $F_{ST}$ ranging from 0.012 to 0.017. The highest pairwise $F_{ST}$ was Fula-1 against the Jola ($F_{ST}$ =0.017).

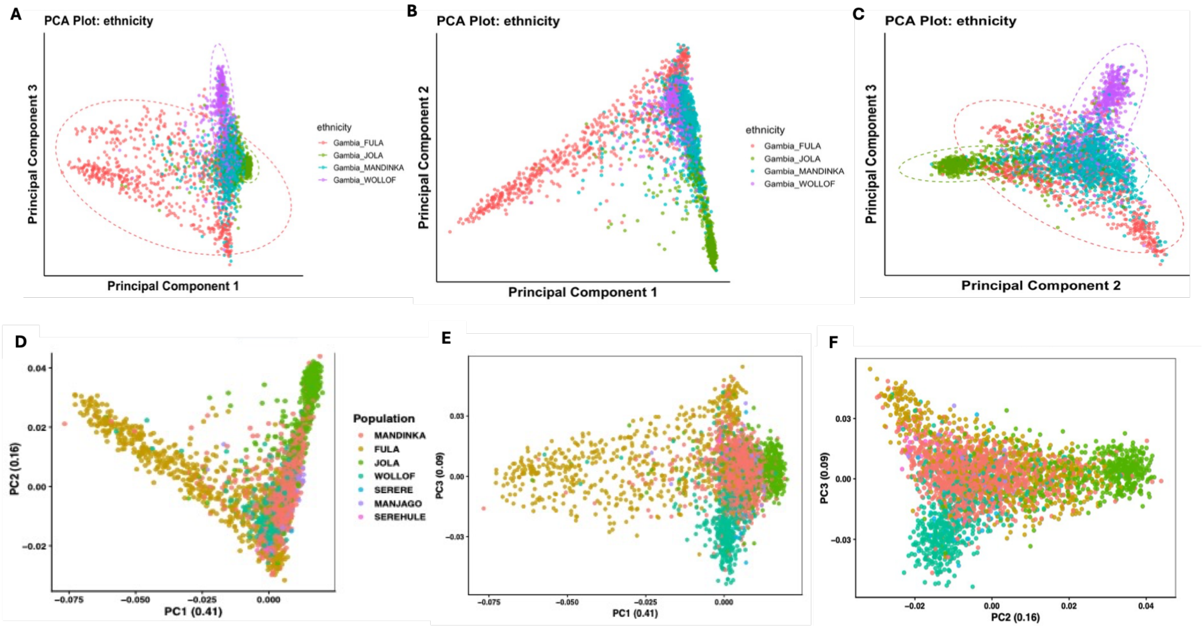


**Supplementary Figure 3: Population structure mirrors ethno-linguistic affiliation using ancestral informative markers. A,B,C)** Principal component analysis results from Plink2[9] using the exact approach employed in MalariaGEN severe malaria GWAS study paper[3]. The first three principal components are presented as they captured about 80% of the variation. D, E,F) Principal component analysis results from smartPCA. The first three principal components presented as they captured about 80% of the variation. The analysis replicated exact population structure reported in MalariaGEN severe malaria GWAS study paper[3].

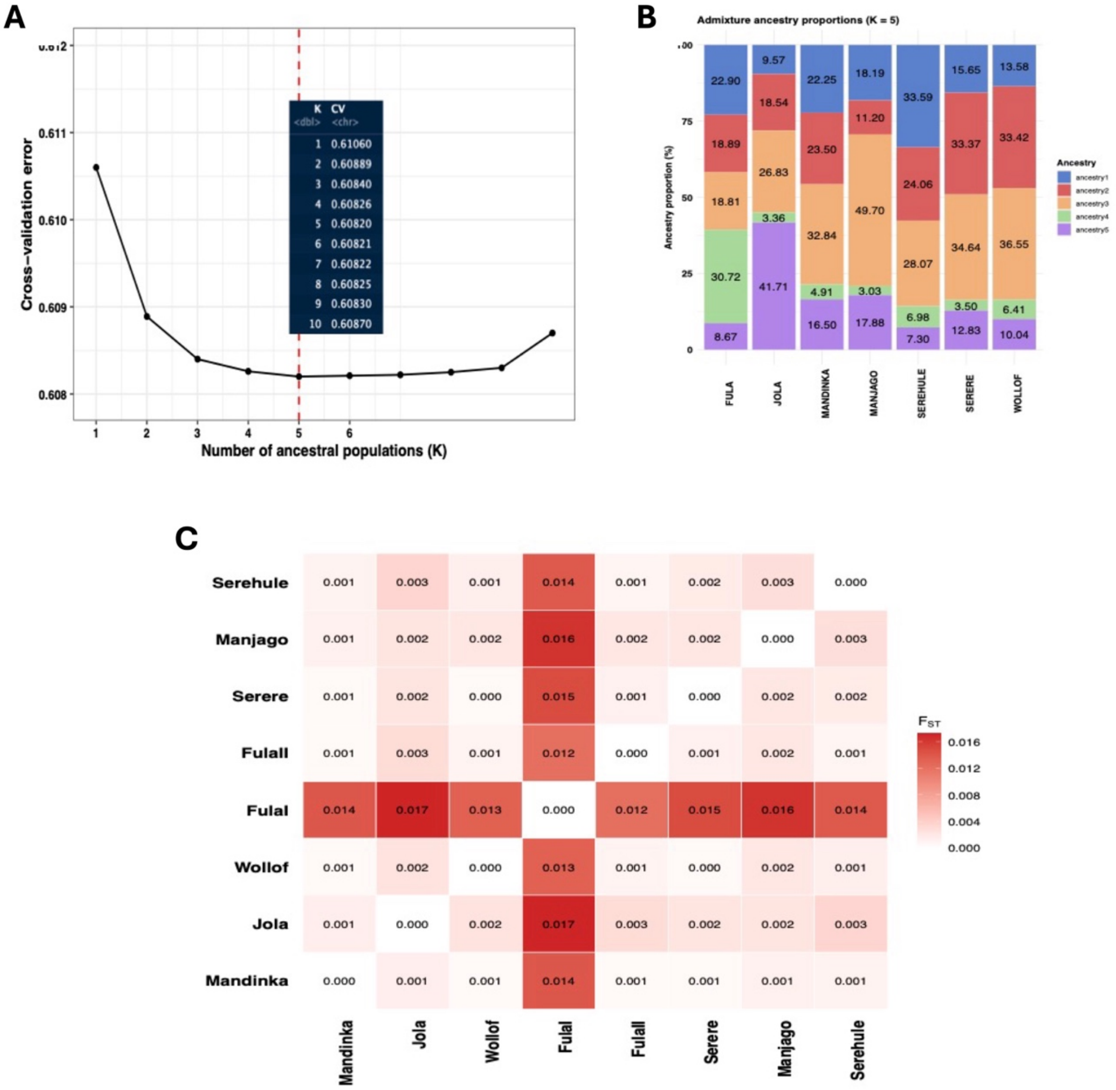


**Supplementary Figure 4: Admixture and Hudson $F_{ST}$ results**. A) ADMIXTURE analysis at showed shared ancestral proportions displayed at K=4 and K=5, respectively. B) the minimum cross-validation error was observed at K=5, indicating intra-ethnic heterogeneity and C) showed ancestral proportions displayed at K=5. D) Pair-wise Hudson $F_{ST}$ extension in the smartPCA tool in the EIGENSOFT software was used to estimate pairwise $F_{ST}$ between ethno-linguistic group including Fula-1 (FulaI) and Fula-2 (FulaII).

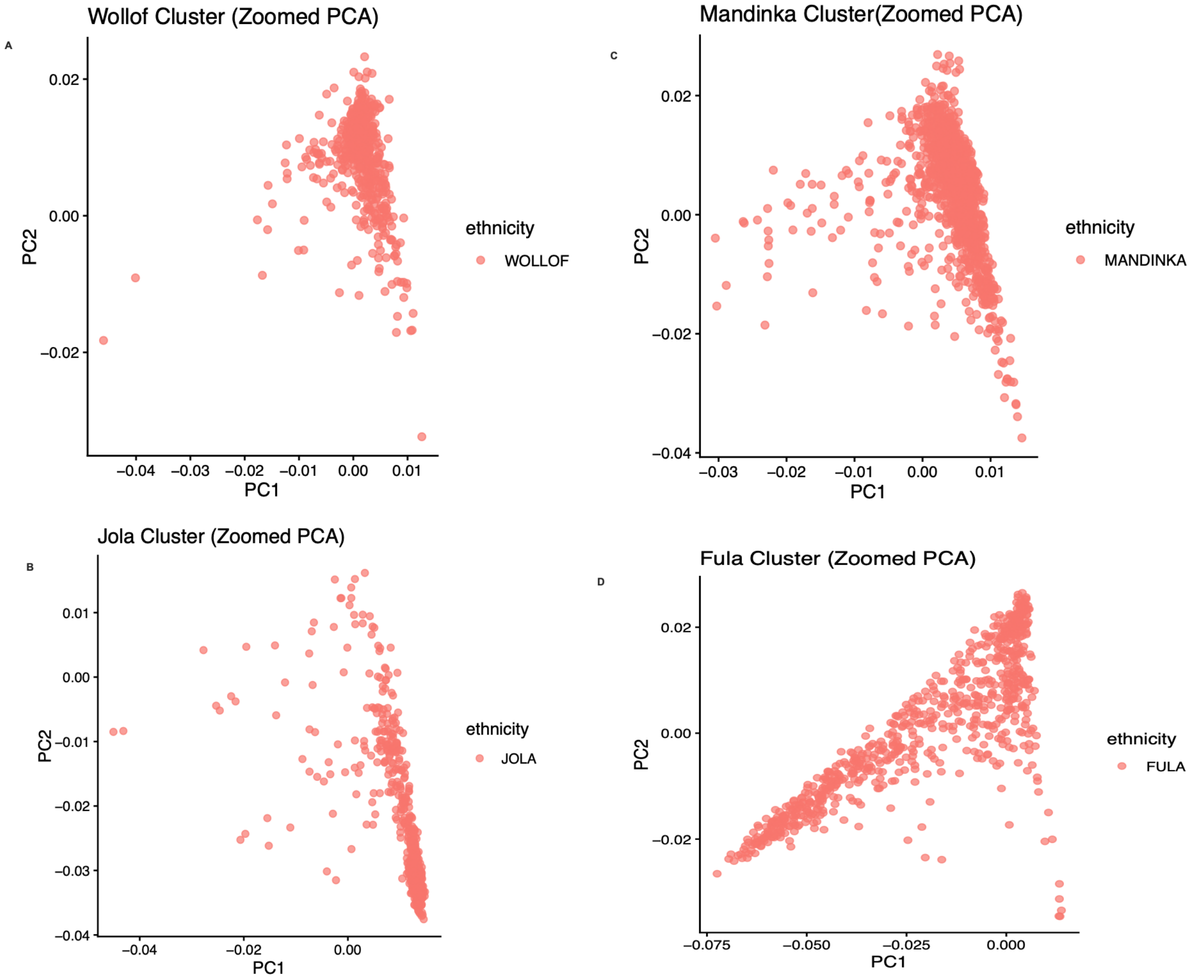


**Supplementary Figure 5: Within ethno-linguistic group PCA analysis using EIGENSOFT SmartPCA**. Principal component analysis of individuals by their self-reported ethnicity showing the distribution and clustering of A) Wollof, B) Jola, C) Mandinka, and E) Fula. Most ethno-linguistic groups formed a central tight cluster, whereas the Fula group formed two major clusters and showed a broader spread.

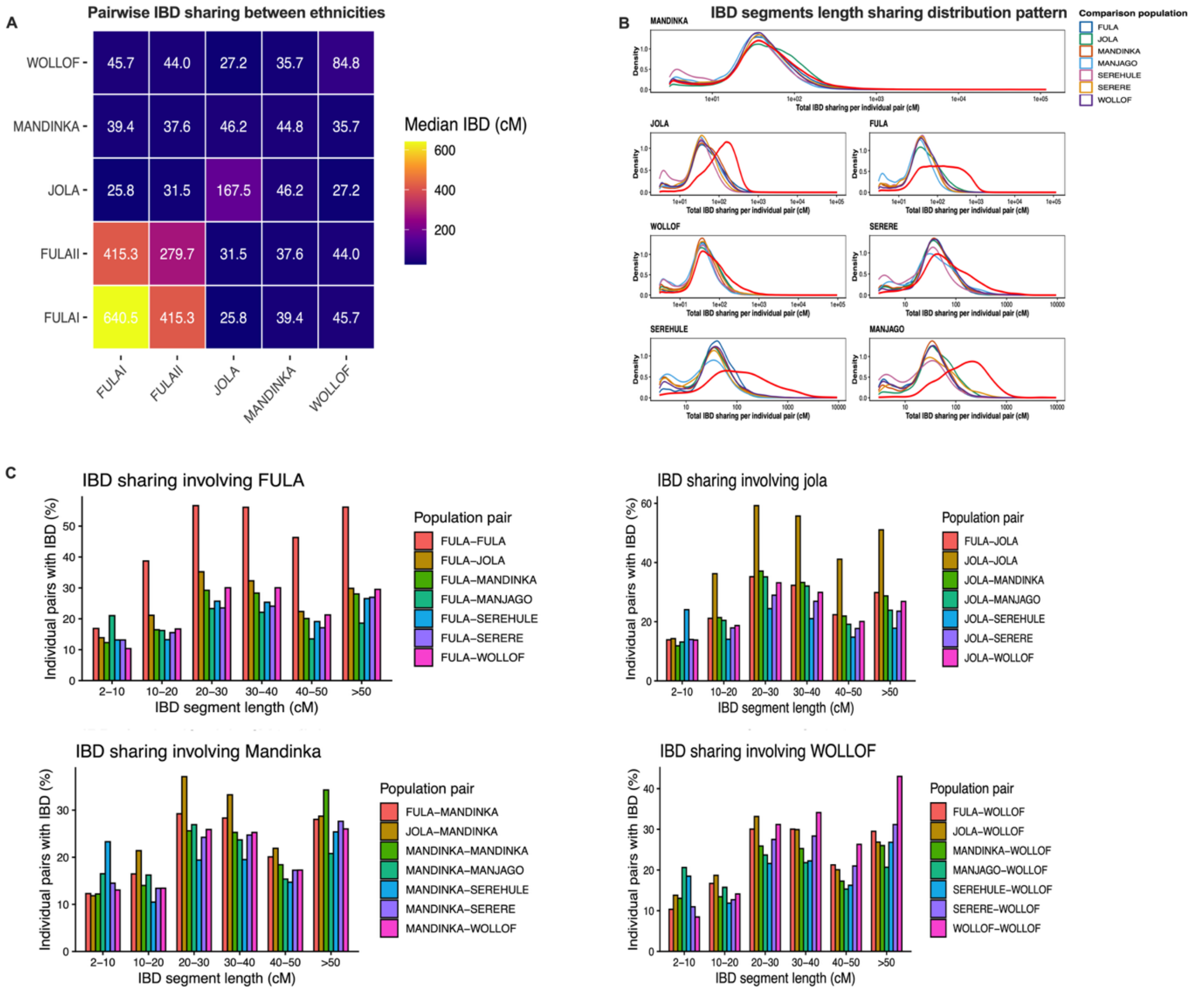



**Supplementary Figure 6. Pairwise total IBD sharing and distribution of IBD segment lengths within and between Gambian ethno-linguistic groups.**

A) Heatmap showing the median total length of IBD segments shared between individual pairs across and within ethno-linguistic groups. B) Density distribution of IBD segment lengths shared within and between ethno-linguistic group pairs. C) Distribution of shared IBD segments across cumulative segment-length categories, illustrating the relative contribution of short- and long IBD segments to within- and between-group sharing. We used pre-defined categories (2-10cM, 10-20cM, 20-30cM, 30-40cM, >50cM)

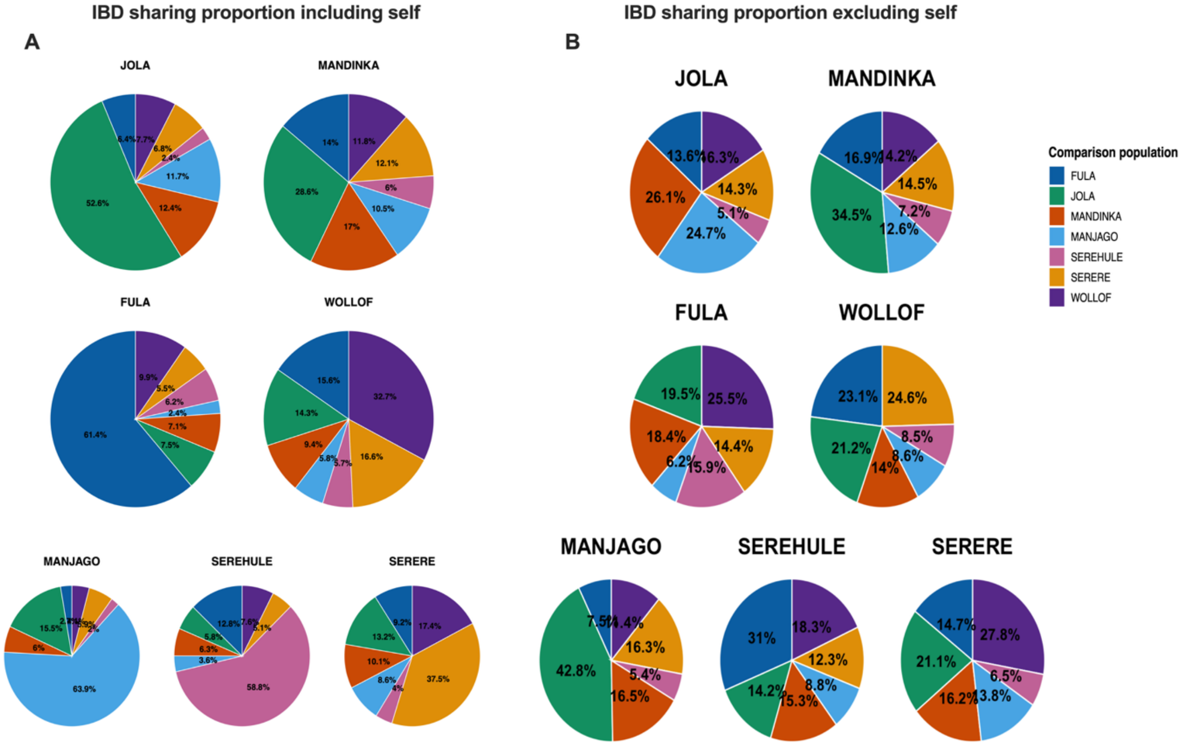


**Supplementary Figure 7. Proportion of IBD sharing across Gambian ethno-linguistic groups.** A) Relative proportions of IBD segments shared within and between ethno-linguistic groups. B) Relative proportions of IBD segments shared exclusively between ethno-linguistic groups, with within-group pairs excluded.

**Supplementary Table 1**: Summary of individual level inbreeding coefficient (F) within ethno-linguistics group in the Gambia

| Ethnicity | n | F_median | Min | Max |
|---|---|---|---|---|
| **FULA** | 644 | 0.0103 | 0 | 0.1598 |
| **JOLA** | 512 | 0.0086 | 0 | 0.1531 |
| **MANDINKA** | 1212 | 0.0079 | 0 | 0.143 |
| **MANJAGO** | 31 | 0.0089 | 0.004 | 0.0232 |
| **SEREHULE** | 33 | 0.0118 | 0.004 | 0.1363 |
| **SERERE** | 40 | 0.0080 | 0.0028 | 0.0664 |
| **WOLLOF** | 534 | 0.0089 | 0 | 0.1567 |

F: EMIBD9 Inbreeding Coefficient from EMIBD9 analysis. Sd: standard deviation

**Supplementary Table 2**: summary statistics of median inbreeding coefficient (F) distribution differences between ethno-linguistic groups

| ethnicity | FULA | JOLA | MANDINKA | MANJAGO | SEREHULE | SERERE |
|---|---|---|---|---|---|---|
| **JOLA** | **5.51E-09** | NA | NA | NA | NA | NA |
| **MANDINKA** | **2.37E-19** | 0.080 | NA | NA | NA | NA |
| **MANJAGO** | 0.070 | 0.840 | 0.323 | NA | NA | NA |
| **SEREHULE** | 0.699 | 0.010 | 0.003 | 0.052 | NA | NA |
| **SERERE** | 0.0030 | 0.152 | 0.585 | 0.237 | 0.008 | NA |
| **WOLLOF** | 0.0030 | 0.029 | 1.63E-06 | 0.559 | 0.143 | 0.049 |

NA: Not applicable

**Supplementary Table 3:** Statistical summary of median total IBD segment length shared within and between ethno-linguistic groups. *P* values were obtained using the Kruskal–Walli’s test followed by Dunn’s post hoc test. ns = not significant.

| Group 1 | Group 2 | Comparison | n | Median total IBD (cM) | Adjusted *P*-value |
|---|---|---|---|---|---|
| **FULA** | WOLLOF | FULA–WOLLOF vs FULA–FULA | 214388 | 43.28 | $<2.2 \times 10^{-16}$ |
| **FULA** | MANDINKA | FULA–MANDINKA vs FULA–FULA | 344695 | 40.39 | $<2.2 \times 10^{-16}$ |
| **FULA** | JOLA | FULA–JOLA vs FULA–FULA | 131125 | 44.41 | $<2.2 \times 10^{-16}$ |
| **FULA** | SERERE | FULA–SERERE vs FULA–FULA | 96303 | 38.07 | $<2.2 \times 10^{-16}$ |
| **FULA** | MANJAGO | FULA–MANJAGO vs FULA–FULA | 41763 | 31.085 | $<2.2 \times 10^{-16}$ |
| **FULA** | SEREHULE | FULA–SEREHULE vs FULA–FULA | 97623 | 39.165 | $<2.2 \times 10^{-16}$ |
| **JOLA** | MANDINKA | JOLA–MANDINKA vs JOLA–JOLA | 486959 | 46.89 | $<2.2 \times 10^{-16}$ |
| **JOLA** | WOLLOF | JOLA–WOLLOF vs JOLA–JOLA | 155360 | 41.85 | $<2.2 \times 10^{-16}$ |
| **JOLA** | SERERE | JOLA–SERERE vs JOLA–JOLA | 101273 | 37.59 | $<2.2 \times 10^{-16}$ |
| **JOLA** | MANJAGO | JOLA–MANJAGO vs JOLA–JOLA | 141724 | 40.435 | $<2.2 \times 10^{-16}$ |
| **JOLA** | SEREHULE | JOLA–SEREHULE vs JOLA–JOLA | 38743 | 30.81 | $<2.2 \times 10^{-16}$ |
| **JOLA** | FULA | JOLA–FULA vs JOLA–JOLA | 131125 | 44.41 | $<2.2 \times 10^{-16}$ |
| **MANDINKA** | FULA | MANDINKA–FULA vs MANDINKA–MANDINKA | 344695 | 40.39 | ns |
| **MANDINKA** | JOLA | MANDINKA–JOLA vs MANDINKA–MANDINKA | 486959 | 46.89 | ns |
| **MANDINKA** | WOLLOF | MANDINKA–WOLLOF vs MANDINKA–MANDINKA | 287597 | 37.65 | ns |
| **MANDINKA** | SERERE | MANDINKA–SERERE vs MANDINKA–MANDINKA | 185793 | 37.86 | ns |
| **MANDINKA** | MANJAGO | MANDINKA–MANJAGO vs MANDINKA–MANDINKA | 157653 | 33.73 | ns |
| **MANDINKA** | SEREHULE | MANDINKA–SEREHULE vs MANDINKA–MANDINKA | 94623 | 33.3 | ns |
| **WOLLOF** | FULA | WOLLOF–FULA vs WOLLOF–WOLLOF | 214388 | 43.28 | $<2.2 \times 10^{-16}$ |
| **WOLLOF** | JOLA | WOLLOF–JOLA vs WOLLOF–WOLLOF | 155360 | 41.85 | $<2.2 \times 10^{-16}$ |
| **WOLLOF** | MANDINKA | WOLLOF–MANDINKA vs WOLLOF–WOLLOF | 287597 | 37.65 | ns |
| **WOLLOF** | SEREHULE | WOLLOF–SEREHULE vs WOLLOF–WOLLOF | 48463 | 35.41 | ns |

| | | | | | |
|---|---|---|---|---|---|
| **WOLLOF** | MANJAGO | WOLLOF–MANJAGO vs WOLLOF–WOLLOF | 50503 | 31.95 | $<2.2 \times 10^{-16}$ |
| **WOLLOF** | SERERE | WOLLOF–SERERE vs WOLLOF–WOLLOF | 127604 | 42.44 | ns |
| **MANJAGO** | MANDINKA | MANJAGO–MANDINKA vs MANJAGO–MANJAGO | 157653 | 33.73 | $<2.2 \times 10^{-16}$ |
| **MANJAGO** | JOLA | MANJAGO–JOLA vs MANJAGO–MANJAGO | 141724 | 40.435 | $<2.2 \times 10^{-16}$ |
| **MANJAGO** | FULA | MANJAGO–FULA vs MANJAGO–MANJAGO | 41763 | 31.085 | $<2.2 \times 10^{-16}$ |
| **MANJAGO** | SERERE | MANJAGO–SERERE vs MANJAGO–MANJAGO | 4103 | 4.47 | $<2.2 \times 10^{-16}$ |
| **MANJAGO** | SEREHULE | MANJAGO–SEREHULE vs MANJAGO–MANJAGO | 16622 | 2.73 | $<2.2 \times 10^{-16}$ |
| **SEREHULE** | FULA | SEREHULE–FULA vs SEREHULE–SEREHULE | 97623 | 39.165 | $<2.2 \times 10^{-16}$ |
| **SEREHULE** | JOLA | SEREHULE–JOLA vs SEREHULE–SEREHULE | 38743 | 30.81 | $<2.2 \times 10^{-16}$ |
| **SEREHULE** | MANDINKA | SEREHULE–MANDINKA vs SEREHULE–SEREHULE | 94623 | 33.3 | $<2.2 \times 10^{-16}$ |
| **SEREHULE** | WOLLOF | SEREHULE–WOLLOF vs SEREHULE–SEREHULE | 48463 | 35.41 | $<2.2 \times 10^{-16}$ |
| **SEREHULE** | SERERE | SEREHULE–SERERE vs SEREHULE–SEREHULE | 23230 | 30.85 | $<2.2 \times 10^{-16}$ |
| **SEREHULE** | MANJAGO | SEREHULE–MANJAGO vs SEREHULE–SEREHULE | 16622 | 2.73 | $<2.2 \times 10^{-16}$ |
| **SERERE** | FULA | SERERE–FULA vs SERERE–SERERE | 96303 | 38.07 | $<2.2 \times 10^{-16}$ |
| **SERERE** | JOLA | SERERE–JOLA vs SERERE–SERERE | 101273 | 37.59 | $<2.2 \times 10^{-16}$ |
| **SERERE** | MANDINKA | SERERE–MANDINKA vs SERERE–SERERE | 185793 | 37.86 | $<2.2 \times 10^{-16}$ |
| **SERERE** | WOLLOF | SERERE–WOLLOF vs SERERE–SERERE | 127604 | 42.44 | ns |
| **SERERE** | MANJAGO | SERERE–MANJAGO vs SERERE–SERERE | 4103 | 4.47 | $<2.2 \times 10^{-16}$ |

**Supplementary Table 4**: Number of IBD segments shared within and between ethno-linguistic groups in the Gambia

| Eth1 | Eth2 | Ethnicity pair | Segments (N) | Comparison population | Number of comparisons | focal ethnicity (n) | Possible pairs | Ibd segments/pair | proportion | percent (%) |
|---|---|---|---|---|---|---|---|---|---|---|
| **FULA** | FULA | FULA-FULA | 1269726 | FULA | 1028 | 1028 | 430128 | 2.95 | 0.614 | 61.38 |
| **FULA** | JOLA | FULA-JOLA | 251031 | JOLA | 845 | 1028 | 691360 | 0.36 | 0.075 | 13.93 |
| **FULA** | MANDINKA | FULA-MANDINKA | 535998 | MANDINKA | 1893 | 1028 | 1566464 | 0.34 | 0.071 | 21.15 |
| **FULA** | MANJAGO | FULA-MANJAGO | 5030 | MANJAGO | 47 | 1028 | 43616 | 0.12 | 0.024 | 5.09 |
| **FULA** | SEREHULE | FULA-SEREHULE | 12909 | SEREHULE | 47 | 1028 | 43616 | 0.3 | 0.062 | 18.95 |
| **FULA** | SERERE | FULA-SERERE | 12379 | SERERE | 50 | 1028 | 46400 | 0.27 | 0.055 | 14.72 |
| **FULA** | WOLLOF | FULA-WOLLOF | 342466 | WOLLOF | 878 | 1028 | 721984 | 0.47 | 0.099 | 25.42 |
| **JOLA** | JOLA | JOLA-JOLA | 823437 | JOLA | 845 | 845 | 277140 | 2.97 | 0.526 | 52.61 |
| **JOLA** | MANDINKA | JOLA-MANDINKA | 877476 | MANDINKA | 1893 | 845 | 1257560 | 0.7 | 0.124 | 40.98 |
| **JOLA** | MANJAGO | JOLA-MANJAGO | 23181 | MANJAGO | 47 | 845 | 35015 | 0.66 | 0.117 | 27.18 |
| **JOLA** | SEREHULE | JOLA-SEREHULE | 4734 | SEREHULE | 47 | 845 | 35015 | 0.14 | 0.024 | 8.24 |
| **JOLA** | SERERE | JOLA-SERERE | 14265 | SERERE | 50 | 845 | 37250 | 0.38 | 0.068 | 19.95 |
| **JOLA** | WOLLOF | JOLA-WOLLOF | 252394 | WOLLOF | 878 | 845 | 579610 | 0.44 | 0.077 | 21.99 |
| **MANDINKA** | MANDINKA | MANDINKA-MANDINKA | 590374 | MANDINKA | 1893 | 1893 | 1423828 | 0.41 | 0.17 | 17.01 |

| | | | | | | | | | | |
|---|---|---|---|---|---|---|---|---|---|---|
| **MANDINKA** | MANJAGO | MANDINKA-MANJAGO | 20272 | MANJAGO | 47 | 1893 | 79336 | 0.26 | 0.105 | 16.45 |
| **MANDINKA** | SEREHULE | MANDINKA-SEREHULE | 11600 | SEREHULE | 47 | 1893 | 79336 | 0.15 | 0.06 | 12.32 |
| **MANDINKA** | SERERE | MANDINKA-SERERE | 24820 | SERERE | 50 | 1893 | 84400 | 0.29 | 0.121 | 22.18 |
| **MANDINKA** | WOLLOF | MANDINKA-WOLLOF | 376634 | WOLLOF | 878 | 1893 | 1313264 | 0.29 | 0.118 | 21.18 |
| **MANJAGO** | MANJAGO | MANJAGO-MANJAGO | 2958 | MANJAGO | 47 | 47 | 1081 | 2.74 | 0.639 | 63.91 |
| **MANJAGO** | SEREHULE | MANJAGO-SEREHULE | 186 | SEREHULE | 47 | 47 | 2209 | 0.08 | 0.02 | 5.61 |
| **MANJAGO** | SERERE | MANJAGO-SERERE | 591 | SERERE | 50 | 47 | 2350 | 0.25 | 0.059 | 14.52 |
| **MANJAGO** | WOLLOF | MANJAGO-WOLLOF | 6465 | WOLLOF | 878 | 47 | 36566 | 0.18 | 0.041 | 9.93 |
| **SEREHULE** | SEREHULE | SEREHULE-SEREHULE | 1469 | SEREHULE | 47 | 47 | 1081 | 1.36 | 0.588 | 58.76 |
| **SEREHULE** | SERERE | SEREHULE-SERERE | 276 | SERERE | 50 | 47 | 2350 | 0.12 | 0.051 | 9.12 |
| **SEREHULE** | WOLLOF | SEREHULE-WOLLOF | 6388 | WOLLOF | 878 | 47 | 36566 | 0.17 | 0.076 | 13.28 |
| **SERERE** | SERERE | SERERE-SERERE | 1336 | SERERE | 50 | 50 | 1225 | 1.09 | 0.375 | 37.5 |
| **SERERE** | WOLLOF | SERERE-WOLLOF | 19634 | WOLLOF | 878 | 50 | 38900 | 0.5 | 0.174 | 33.94 |
| **WOLLOF** | WOLLOF | WOLLOF-WOLLOF | 300926 | WOLLOF | 878 | 878 | 302253 | 1 | 0.327 | 32.66 |

### Supplementary Note 2. Candidate loci identified by selection scans

Based on the genome-wide scan using iHS to identify genomic loci undergoing positive selection, we identified 135 outlier SNPs representing candidate selection signals in 46 genes distributed across several chromosomes (**Figure 4A; Supplementary Figure 8A; Supplementary Data 2**). Variant functional consequences were annotated using Ensembl[10]. The outlier variants were predominantly located in intronic (42%), regulatory (37%), and intergenic (18%) regions, while three variants were located within 3′ untranslated regions.candidate regions identified by the selection of scans overlap genes with roles in immunity, cellular stress, metabolism, and other physiological processes (Figure 4A; Supplementary Data 2). These annotations provide biological context, but the selection statistics do not establish the causal variant, phenotype, or selective pressure.

Genes mediating innate immunity further illuminate infection-driven evolution in the Gambia (Figure 5A, Supplementary Data 2). TRAF3IP2 in chromosome 6 serves as an adaptor in IL-1/IL-17 signalling and NFKB signalling pathways and linked to autoimmune and chronic inflammatory diseases in European ancestry such as psoriatic arthritis and systemic lupus erythematosus[11,12]. However, TRAF3IP2 positive selection in the Gambia could be explained by competitive coevolution between human and infectious pathogens[13]. ITGAE (chromosome 17; CD103) is a receptor for cadherin and mediates adhesion between mucosal intra-epithelial T-lymphocytes and epithelial cells. Triska et al. 2017 study found ITGAE to be undergoing positive selection in the western Sahelian population including Gambia, consistent with adaptation to gastrointestinal and respiratory pathogens prevalent in Gambian agro-ecosystems. The regions with strongest signal in the chromosome 3 overlapped with CDCP1 gene, a transmembrane protein with tumour pro-metastatic activity which was found to be highly expressed in the late-stage and castrate-resistant prostate cancer [14] as well as other cancers such as Melanoma [15]and colon cancers[16].

We also found high haplotype homozygosity around the Chr6:29.5-29.6Mb which overlapped genes such as UBP, GABBR1 and TMEM183AP1 (**Supplementary**

**Figure 5A and Supplementary Data 2).** GABBR1 encodes a receptor for gamma-aminobutyric acid gene, which is the main inhibitory neurotransmitter in the mammalian central nervous system and implicated in brain disorders and schizophrenia[17]. Due to its role in the central nervous system (CNS) development alongside protocadherin 17 (PCDH17) in chromosome 13[18] and HS3ST2 in chromosome 16[19], GABBR1 could be involve in the neuroprotection against cerebral malaria. Hence further studies needed for exploration of the genomic region overlapping with genes involve in central nervous system development within the context of malaria as 50% of the study populations were sampled from children with severe malaria[3]. The selective sweeps in chromosome 14 overlapped with the coding region for CEP128 gene involved in male fertility, increasing a reproductive capacity via active spermatogenesis[20]. It has also been shown to be putatively associated with type 2 diabetes (T2D) insulin secretion in meta-analysis of T2D GWAS[21] (**Figure 5A; Supplementary Data 2**).

Regarding the hapFLK, the peak statistic mapped to *CKAP5*, which is expressed in a wide range of cell types and is functionally implicated in cellular growth and development through maintenance of microtubule integrity[22-24]. *CKAP5* has been identified as a therapeutic target in cancer owing to its role in mitotic progression, DNA damage response and repair. Variants driving this signal were predominantly intronic or intergenic (mainly near *F2*), which could be attributed to genetic hitchhiking of linked loci along the evolutionary selected haplotype (Figure 4C and Supplementary Data 1).

Additional hapFLK candidates included FRMD3 on chromosome 9 and ME2 on chromosome 18. *FRMD3* encodes FERM domain-containing protein 3, a single-pass transmembrane protein of the FERM family (4.1, ezrin, radixin, moesin) involved in cytoskeleton–plasma membrane interactions and maintenance of cellular integrity and shape[25]. Despite its evolutionary effects in supporting growth and development, *FRMD3* has been implicated in diabetic kidney disease development, suggesting a potential link between metabolic stress and cellular structural adaptation in this environment[25]. Another candidate energy metabolic-related gene under positive selection is *ME2* on chromosome 18, which encodes mitochondrial NAD-dependent malic enzyme catalysing the conversion of malate to pyruvate to supply ATP and maintain redox balance[26] (Figure 4C and Supplementary Data 1).

Beyond the MHC, several candidate regions involved in cellular stress responses, ion transport and metabolic regulation showed evidence consistent with recent positive selection (Figure 5A, Supplementary Data 2). Among these, KCNN3 on chromosome 1 emerged as a strong iHS outlier (lead SNP rs1218570, iHS=-5.6), suggesting recent selection in the Gambian population. KCNN3 encodes a calcium-activated potassium channel involved in neuronal excitability and membrane repolarization, consistent with physiological adaptation in environmental stress-response pathways, and polymorphisms in KCNN3 have been associated with several neural disorders, including schizophrenia[27] and atrial fibrillation[28]. Herraez et al. 2023 study also reported selective sweeps around KCNN3 in chromosome 1 in several non-African populations–East Asia, Han, Japanese and Xibo[29].

We identified additional signatures of metabolic adaptation involving genes associated with lipid and carbohydrate metabolism. Specifically, selective sweep signals were observed near alcohol dehydrogenases 7 (ADH7) gene on chromosome 4 and PPARG on chromosome 3, both of which play important roles in metabolic regulation, including lipid homeostasis and glucose metabolism. Previous studies have reported evidence of positive selection involving ADH7 in African populations, potentially reflecting adaptation related to lipid metabolism and dietary variation[30] with similar signals also described in Japan populations[31]. The strongest signal on chromosome 19 overlapped SHPK (previously known as *CARL*), a gene involved in glucose metabolism and macrophage activation pathways[32]. These findings are consistent candidate adaptation at metabolic and immunometabolic pathways within Gambian populations.

#### Additional candidate loci implicate environmental and metabolic adaptation

Given the extensive selective sweep observed across the LCT region, additional nearby metabolic genes, including *DARS* and *ZRANB3* may have hitchhiked within the selected haplotype block. However, a recent GWAS conducted in sub-Saharan African populations from Ghana, Nigeria, and Kenya identified *ZRANB3* as a novel locus associated with type 2 diabetes, with subsequent functional gene knockdown validation in zebrafish demonstrating reduced pancreatic beta-cell mass and insulin secretion[33]. This suggests that the signal in the locus may be independently and differentially under selection in some local populations (Figure 5B-C, Table 2). Additional candidate regions were observed near *TRPV1/3*, *UCP3*, *SPINT2* and *PPP1R14A/PPP1R16B*, genes involved in thermosensation, mitochondrial energy metabolism, protease regulation and cellular contractility, respectively[34,35]. *TRPV1/3* encodes temperature-sensitive ion channels involved in sensory and cellular responses to environmental stimuli[36,37], while *UCP3* contributes to mitochondrial uncoupling, fatty-acid oxidation and regulation of reactive oxygen species[38]. A comprehensive list of genes exhibiting evidence of positive selection across the studied populations is provided in Supplementary Data1.

**Mandinka-specific candidate selection signature:** In the Mandinka population, the largest ethno-linguistic group and historically among the earliest settlers in The Gambia, selective sweeps implicated genes involved in tissue integrity, cellular adhesion, metabolism, and immune regulation (Supplementary Data 4,8,9; Supplementary Figure 9G). These included SHROOM3, ADAM28, ITGA5, COL8A1, and CSMD2, alongside metabolic and DNA maintenance genes such as FAM46B and DCTD. Additional immune-related signals included HLA-DQA2, APOL3, APOL5, and DAPK1. The strongest Mandinka-specific signal on chromosome 1 overlapped FAM46B (Supplementary Figure 9G), a gene involved in endoplasmic reticulum stress response, metabolic adaptation, and inhibition of cellular proliferation, with emerging evidence linking it to protection against prostate cancer progression[39].

**Jola-specific candidate selection signature:** Additional Jola-specific adaptive signals included candidate genes associated with environmental adaptation, metabolism, muscular function, and neurological development. These included TRPV3, SENS2, DPP4, and multiple olfactory receptor family genes implicated in humid-environment adaptation and food metabolism[40,41] as well as TTN, MB, and MYH9, which are involved in muscle development and physical endurance[42]. Signals were also observed in AJAP1 and GRIK3, genes associated with central nervous system development and neurological function[43,44] (Supplementary Data5, 7, 8).

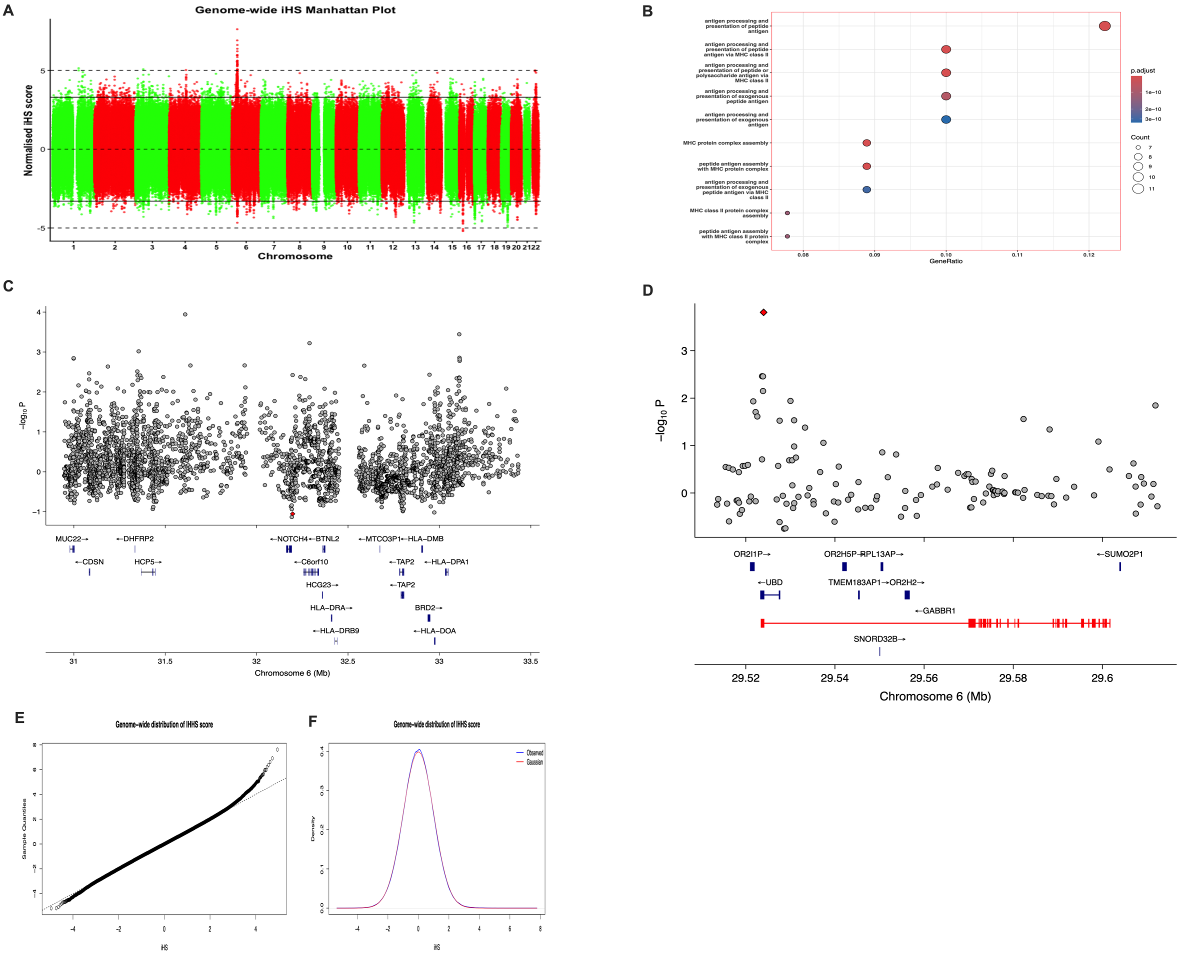


**Supplementary figure 8:** A) Manhattan plot of iHS values across SNPs with a threshold set at $-log10_P \geq 5.0$ (dashed) and $-log10_P \geq 3.5$ (solid)|. (B) Gene ontology enrichment analysis of chromosome 6 loci overlapping the HLA region (chr6:29–34 Mb). (C) LocusZoom plot of the top selection signal in the HLA genomic locus (chr6:31–34 Mb) and (D) the second top selection signal overlapping the *GABBR1* gene on chromosome 6 (chr6:29–30 Mb), putatively involved in cerebral malaria resistance[39]. E) Q-Q plot of observed versus expected iHS values, showing deviation at the tail, suggestive of selection-driven differentiation. F) Distribution of observed iHS scores across SNPs, which approximates a Gaussian distribution.

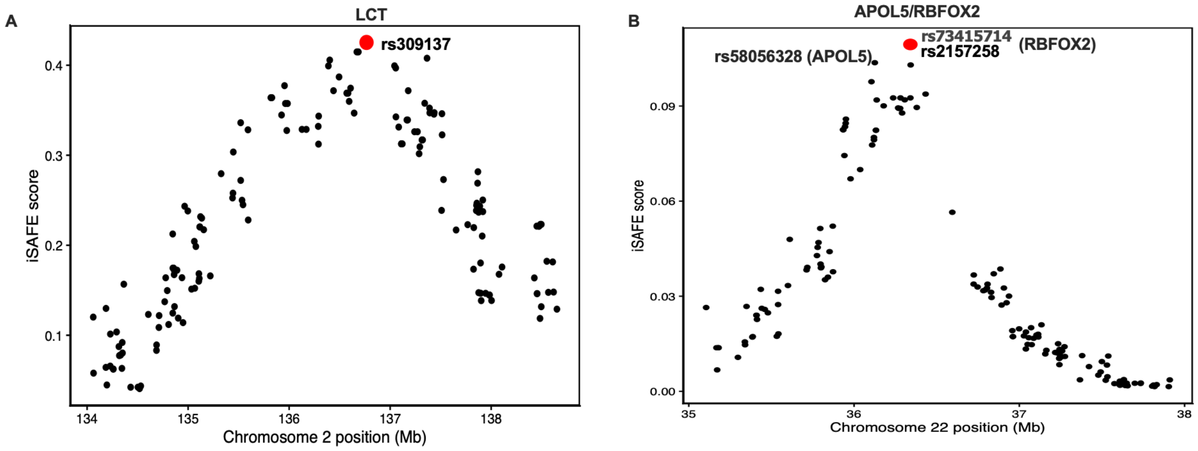


**Supplementary Figure 9. Evolutionarily selected variants identified by iSAFE.** A) Strong positive selection signal at the *LCT* locus on Chr2:134–139 Mb in the Fula ethno-linguistic group. B) Ethnic-specific selection signal in the Jola population at the *RBFOX2*/*APOL5* region on Chr22: 35–38 Mb. iSAFE ranks variants within broad selective-sweep regions by their contribution to the selection signal, using haplotype-based coalescent patterns in the “shoulders” of the sweep to pinpoint the most likely favoured mutations.

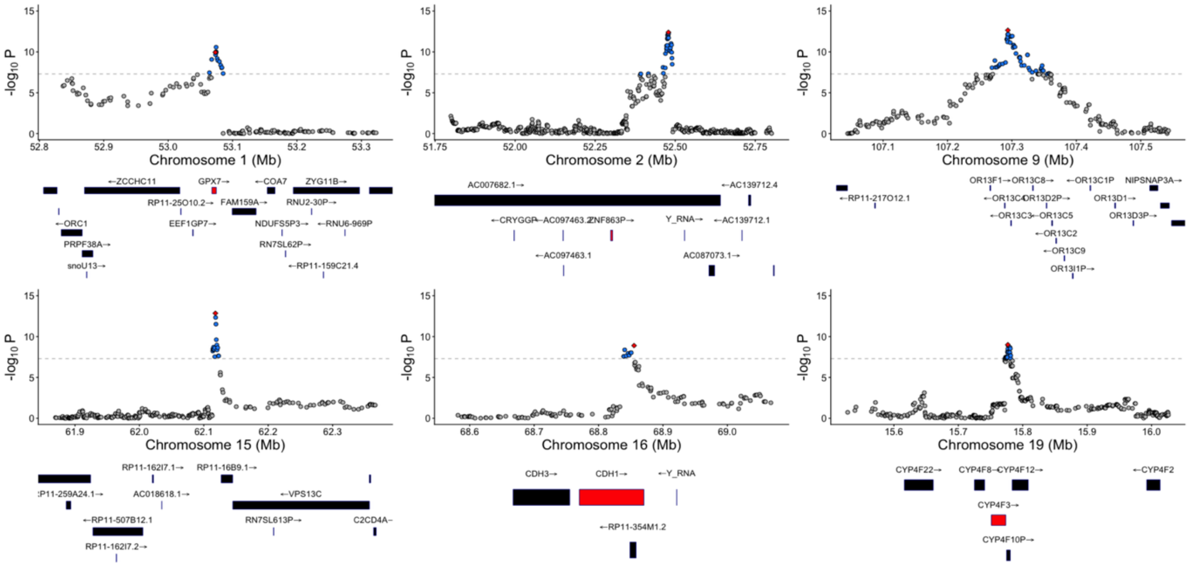


**Supplementary Figure 10. LocusZoom plots of candidate genomic loci identified by XP-EHH analysis.** Regional association plots illustrating genomic loci with elevated XP-EHH signals, corresponding to variants exceeding the predefined significance threshold ($-\log_{10}P$). The plots show the overlapping genes of XP-EHHderived significance values across each candidate loci, highlighting potential selection signals and nearby genes.

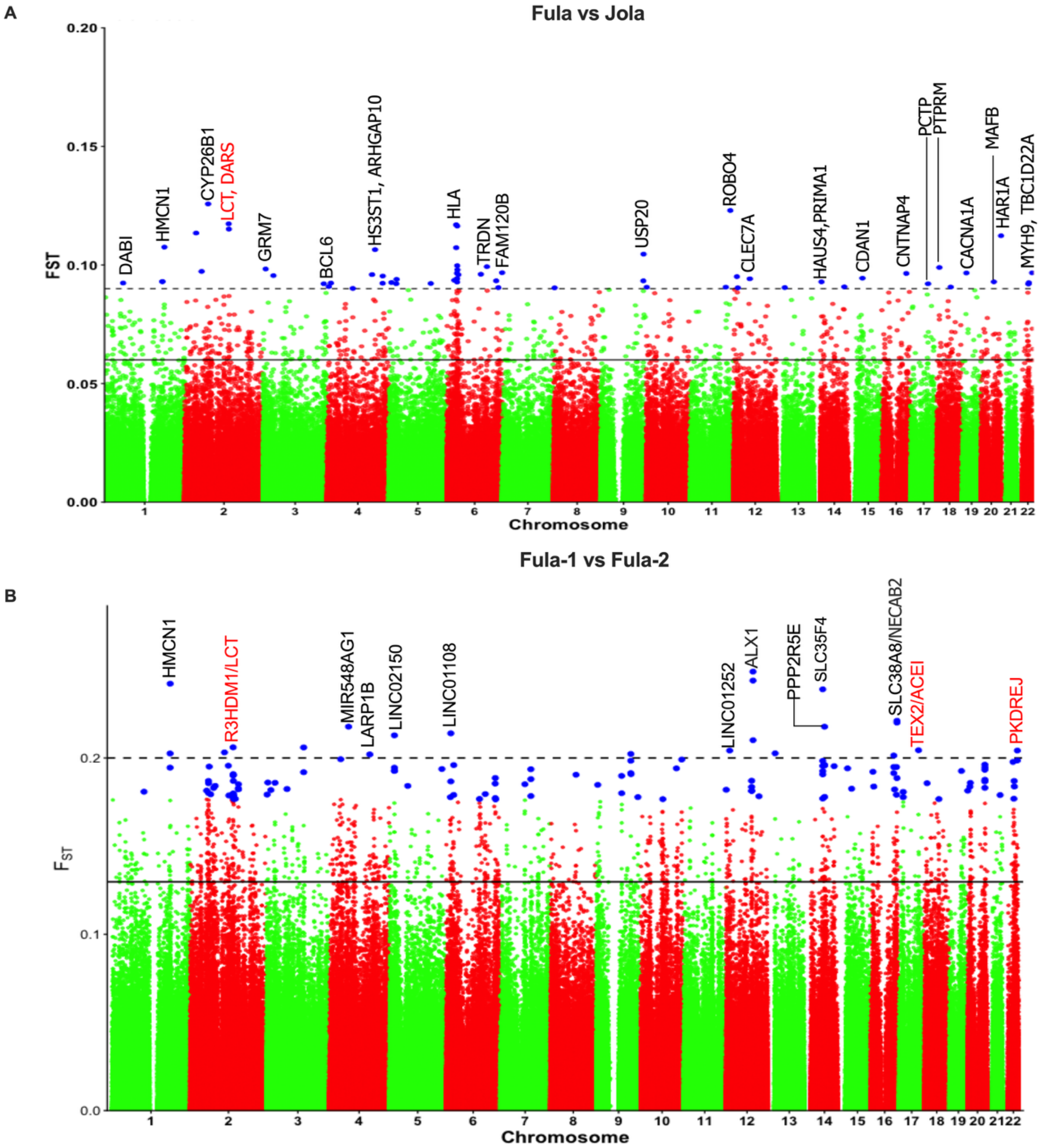


**Supplementary Figure 11**: Genome-wide *FST* differentiating Fula ethno-linguistic groups. A) Genome-wide *FST* between Fula and Jola reveals loci that differentiate Fula in general from Jola. B) Genome-wide *FST* between Fula-1 and Fula-2 reveals loci that differentiate Fula-1 and Fula-2.
